# Oxygen gradients rewire interaction networks in the oral-respiratory microbiome

**DOI:** 10.64898/2026.12.17.774739

**Authors:** Seungwoo Jeong, Sophie M. P. Pickelner, Sina Bonakdar, Yvonne J. Huang, Ariangela J. Kozik, Kelly B. Arnold

## Abstract

The oral-respiratory microbiome is critical to airway health, yet cataloging species presence alone fails to explain which communities transition to disease. Community stability depends on interspecies dynamics continuously reshaped by local physiological conditions like anatomical oxygen gradients. Deciphering how these interactions shift across oxygen levels is essential for understanding health-to-disease transitions, though challenging to measure in humans. Here, we present an experimentally parameterized generalized Lotka-Volterra (gLV) dynamic model capturing interactions among three prevalent commensals—Prevotella melaninogenica, Streptococcus mitis, and Rothia mucilaginosa—across a physiologically relevant oxygen gradient (0%, 5%, and 21% O2). Monoculture and pairwise co-culture growth assays yielded species-specific growth rates, carrying capacities, and interaction coefficients. Across all oxygen conditions, interaction networks were facilitation-dominated, supporting stable three-species coexistence and elevating total community biomass by 20% to 70% compared to monocultures. At 0% and 5% O2, S. mitis dominated community biomass (43%– 50%) and supplied the network’s sole competitive interaction. Dominant facilitative partners reorganized across oxygen levels: R. mucilaginosa provided primary facilitation at 0% O2, whereas P. melaninogenica led facilitation at 5% and 21% O2. Notably, at 21% O2, P. melaninogenica exerted disproportionate facilitative influence despite comprising only 4.3% of total biomass. Sensitivity analyses confirmed intrinsic growth rates and self-limitation as primary drivers of community composition, with minimal impact from initial abundances. This work establishes the first experimentally parameterized dynamic model for oral-respiratory commensals across an oxygen gradient. By uncovering how minority species strongly influence community structure, this framework provides a baseline for understanding airway homeostasis and modeling transitions to clinically relevant dysbiosis.

**Importance:** Sequencing studies have cataloged which bacteria inhabit the human airway, but a catalog cannot fully explain how resident species interact and how those relationships change with respiratory disease. This is complicated by the fact that oxygen availability varies across the respiratory tract, from the mouth to the deep lung and in disease, yet its influence on bacterial interactions remains poorly understood. We combined laboratory growth experiments and mathematical modeling to study three common oral-respiratory bacteria across three oxygen conditions. Our models showed that the three species generally supported one another more often than they competed, although oxygen availability changed which species most strongly supported the others. At the highest oxygen level, *Prevotella melaninogenica* exerted strong facilitative effects despite its low abundance. These findings demonstrate that species abundance alone may not capture ecological influence. Our approach provides a foundation for investigating how environmental changes reshape microbial interactions and may contribute to disrupted communities in respiratory disease.

## Introduction

Culture-independent sequencing has transformed our understanding of the respiratory microbiome by cataloging bacterial diversity, identifying disease-associated taxa, and revealing compositional shifts across clinical conditions. Yet sequencing alone cannot explain the ecological rules that generate these community patterns, predict responses to environmental perturbations, or identify therapeutically targetable interactions.

Addressing these questions requires a different approach. Dynamic computational models that quantify microbiome dynamics as a function of intrinsic growth rates and species interaction coefficients offer a powerful tool to decipher the governing principles of airway dysbiosis and identify high-leverage species interactions for therapeutic modulation.

A key challenge in establishing a mechanistic understanding of the respiratory microbiome is that the airways are not uniformly oxygenated. An anatomical oxygen gradient extends from the oral cavity (15%–21% O_2_) through the upper airway (5%– 10% O_2_) to anaerobic niches in the distal lung (0% O_2_), and varies with mucus-obstructed airways and diseased states such as chronic obstructive pulmonary disease, cystic fibrosis, and idiopathic pulmonary fibrosis (1–7). These variations create distinct microenvironments that can fundamentally alter microbial growth and interspecies cross-talk. However, how fluctuating oxygen levels reshape commensal interactions across this continuous mucosal surface remains poorly defined.

Clinical studies have identified a reproducible, low-biomass community of oral-respiratory commensals whose composition tracks with health and disease (1). Three prevalent species—*Prevotella melaninogenica*, *Streptococcus mitis*, and *Rothia mucilaginosa*—colonize the continuous mucosal surface from the oral cavity to the upper airway. These species possess distinct physiological features: *P. melaninogenica* is an aerotolerant anaerobe, *S. mitis* is a highly adaptive facultative commensal, and *R. mucilaginosa* is a facultative biofilm producer (8–10). Their wide prevalence and distinct metabolic preferences make them ideal model organisms to examine how oxygen availability alters commensal interactions. Yet, despite their clinical relevance, the competitive, facilitative, or neutral interactions among these species remain quantitatively uncharacterized.

To model such interactions, we created a generalized Lotka-Volterra (gLV) framework using ordinary differential equations to capture community dynamics through intrinsic growth rates and pairwise interaction coefficients derived from empirical data (11, 12). We have previously used gLV-based modeling in the vaginal microbiome to identify parameters governing community stability and transitions to dysbiosis (13), as well as to guide the rational *in silico* design of probiotic therapies across virtual patient populations (14). Extending this framework to the oral-respiratory tract provides a complementary approach to isolate pairwise interactions and disentangle complex, multi-species networks that are difficult to resolve experimentally. To our knowledge, no experimentally parameterized dynamic model currently characterizes oral-respiratory community interactions across an airway oxygen gradient. Here, we combined monoculture and pairwise co-culture measurements with the gLV framework to construct three-species dynamic models at 0%, 5%, and 21% O_2_. We evaluated how oxygen availability alters species-specific growth rates, the strength and direction of interspecies interactions, overall community composition, and system stability. This work establishes a quantitative baseline for oral-respiratory community organization and provides a foundation for investigating how environmental perturbations reshape commensal interactions in respiratory disease.

## Results

### Parameterization of the three-species gLV model at 5% O_2_

We first characterized community interactions at 5% O_2_, which was chosen as a physiologically relevant range for the upper airway, to establish a reference parameter set for the three-species model. We generated growth curves for *P. melaninogenica*, *S. mitis*, and *R. mucilaginosa* in monoculture and pairwise coculture. We then used these measurements to estimate species-specific growth rates, self-limitation coefficients, and interspecies interaction terms following the parameterization approach applied in our previous work (14) (Fig. 1).

**Figure 1.**
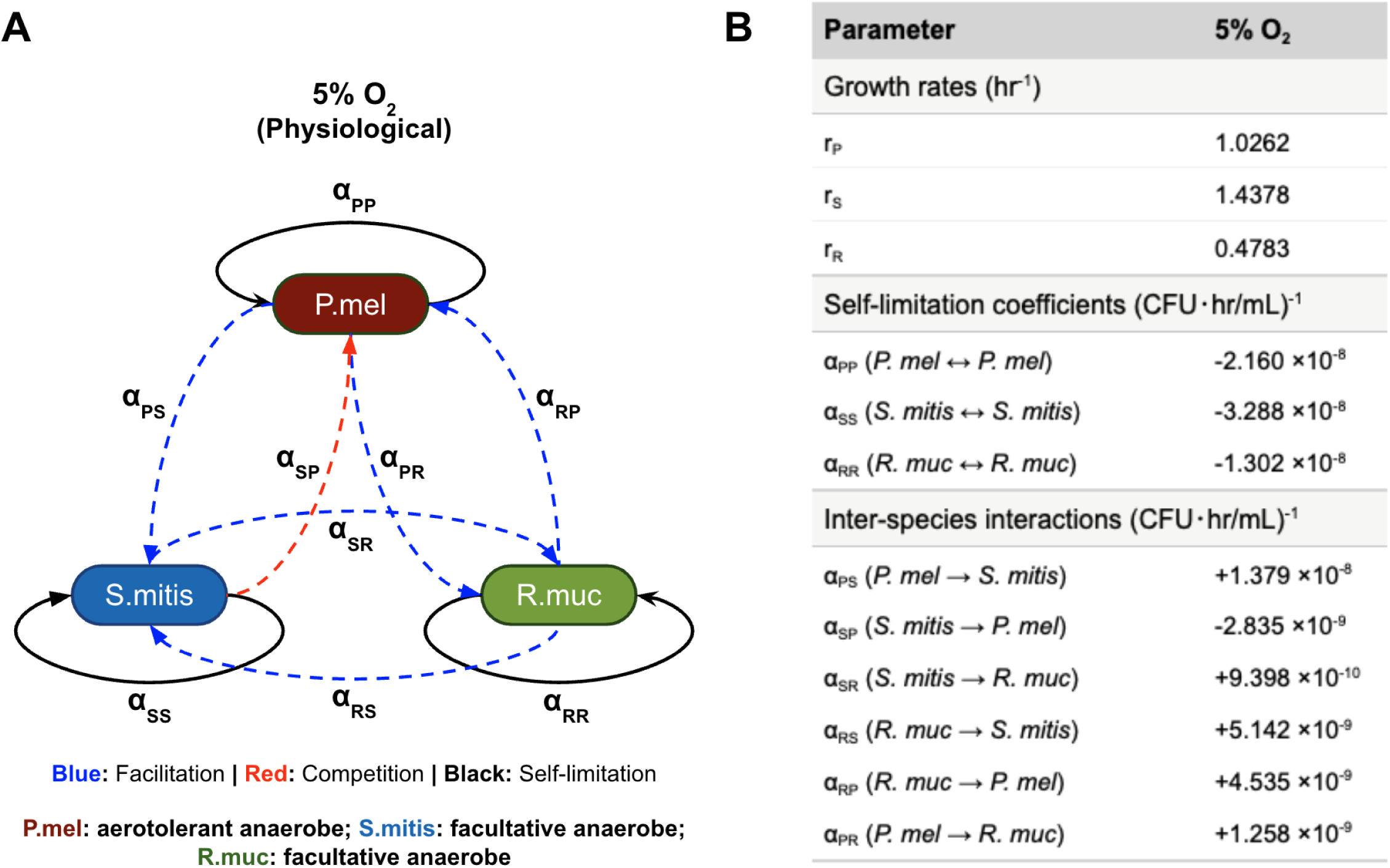
Inferred interaction network at 5% O_2_. (A) Three-species interaction network parameterized from monoculture and pairwise coculture data. Dashed arrows represent interspecies interactions (ɑ_ij_). Arrow direction indicates the effect of species i on species j. Facilitative and competitive interactions are shown in blue and red, respectively. Solid loops represent self-limitation. The only negative interspecies interaction is the effect of *S. mitis* on *P. melaninogenica*. (B) Fitted growth rates, self-limitation coefficients, and interspecies interaction coefficients for the three-species model at 5% O_2_.

To obtain the growth rate of each species, we fitted the monoculture growth data for all three species at 5% O_2_ using the logistic model. Intrinsic growth rates varied approximately threefold across the community. *S. mitis* grew fastest at 1.44 hr^-1^. *P. melaninogenica* followed at 1.03 hr^-1^. *R. mucilaginosa* grew slowest at 0.48 hr^-1^.

Carrying capacities fell within a narrower band of 3.67 to 4.75 × 10^7^ CFU/mL. Self-limitation coefficients (α_ii_ = -r/K) followed the same ordering as the growth rates. *S. mitis* exhibited the strongest density-dependent self-restraint (Fig. 1).

We next used the data to determine how the three species influenced one another at 5% O_2_. Pairwise coculture experiments compared to monoculture experiments allowed us to estimate all six interspecies interaction coefficients using the Gause formulation under the actor-first convention in which α_ij_ denotes the effect of species i on species j. Five of six coefficients were facilitative (Fig. 1). The strongest facilitative effect was from *P. melaninogenica* to *S. mitis* (α_PS_ = +1.38 × 10^-8^ mL/(CFU · hr)). The only competitive interaction occurred in the opposite direction from *S. mitis* to *P. melaninogenica* (α_SP_ = -2.84 × 10^-9^ mL/(CFU ·hr)). Overall, *P. melaninogenica* to *S. mitis* was approximately fivefold greater than the reciprocal competitive effect.

We next tested whether the inferred 5% O_2_ parameter set was internally consistent and robust to replicate variability. All six equilibrium residuals were below 2 × 10^-16^ hr^-1^, indicating that the inferred parameters satisfied the steady-state equations of the gLV model to numerical precision. Recomputing the interaction coefficients across all combinations of replicate logistic fits also preserved the qualitative sign of every interaction. Thus, the inferred facilitative and competitive relationships were robust to replicate-level variation.

### Community dynamics and time to equilibrium at 5% O_2_

We used measured parameters to create a 3-species gLV model that predicted community composition over time as a function of the growth rate, interaction terms, and initial abundance of each species at 5% O_2_. All three species were simulated together in community from their measured monoculture inocula (1.09 to 1.22 × 10^6^ CFU/mL) over 50 hours. This analysis tested whether the pairwise-derived parameter set predicted stable three-species community dynamics when all species were modeled simultaneously.

All three species grew monotonically toward a stable steady state (Fig. 2). Their trajectories were similar during the first hour but diverged thereafter according to differences in intrinsic growth and interaction inputs. *S. mitis*, the fastest-growing species, reached a steady-state abundance of 7.11 × 10^7^ CFU/mL by approximately 9 hours. *P. melaninogenica* approached 4.79 × 10^7^ CFU/mL, close to its monoculture carrying capacity. *R. mucilaginosa* grew more gradually to 4.65 × 10^7^ CFU/mL. Total community biomass reached 1.66 × 10^8^ CFU/mL at steady state. This value was approximately 30% above the summed monoculture carrying capacities (1.28 × 10^8^ CFU/mL). This increase was consistent with the facilitation-dominated interaction network inferred at 5% O_2_.

**Figure 2.**
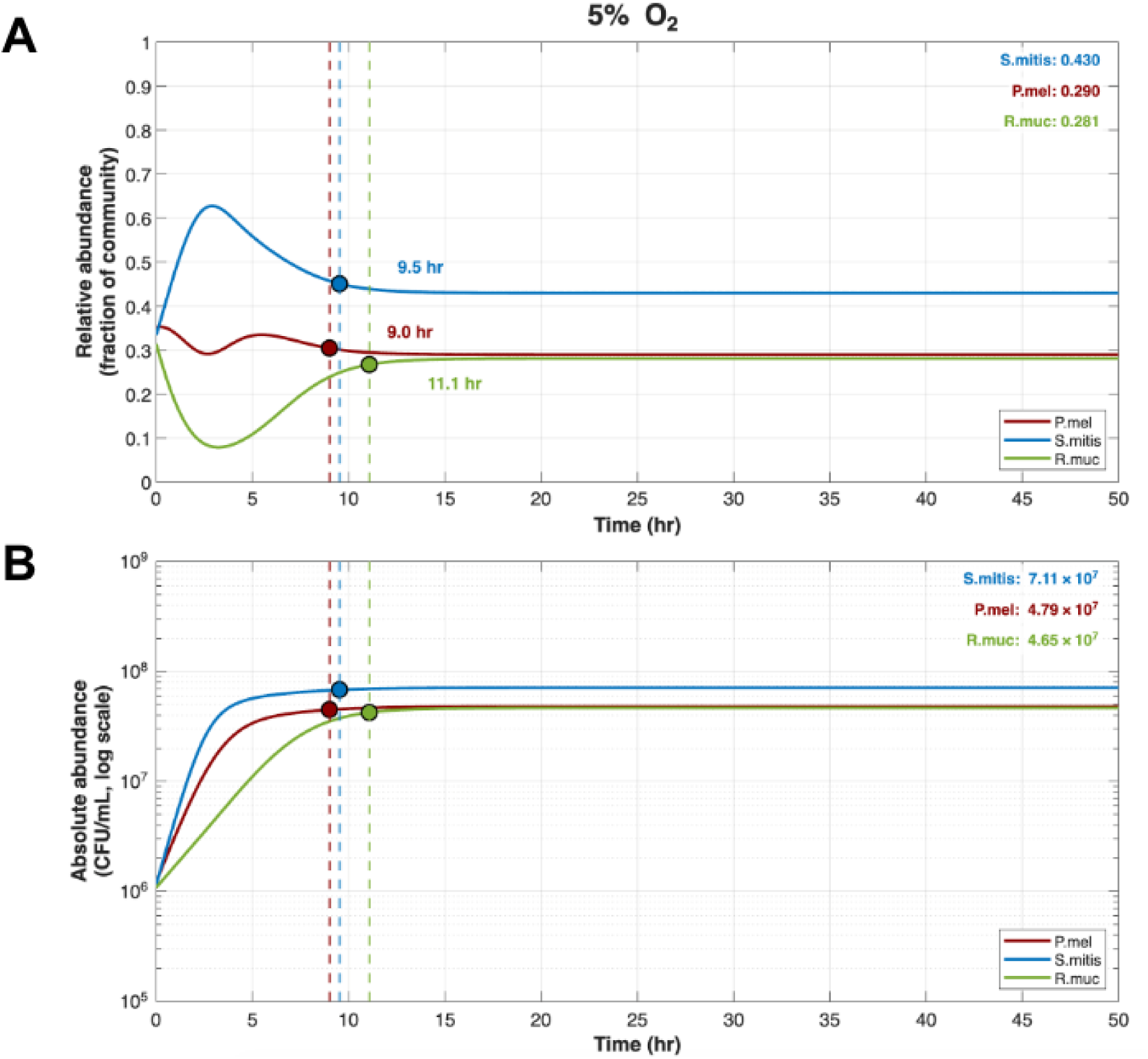
Three-species community dynamics at 5% O_2_. Simulated trajectories from the fitted parameter set, starting from experimentally measured inocula. (A) Relative abundance. (B) Absolute abundance (CFU/mL, log scale). Filled circles and dashed lines mark t_95_, the time at which each species enters and remains within 5% of its final relative abundance. Equilibrium values are shown at the upper right of each panel.

Relative community composition changed transiently before stabilizing (Fig. 2A). The three species initially had relative abundances between 30% and 40% because their inocula were similar. Between 2 and 4 hours, *S. mitis* briefly increased to nearly 60% of the community, while *R. mucilaginosa* fell below 10%. From approximately 5 hours onward, *R. mucilaginosa* recovered rapidly, and its relative composition stabilized by about 11 hours.

We quantified the time to equilibrium using t_95_, defined as the first time at which each species entered and remained within 5% of its final relative abundance. *P. melaninogenica* reached t_95_ at 9.0 hours, *S. mitis* at 9.5 hours, *R. mucilaginosa* at 11.1 hours (Fig. 2A). The slower equilibration of *R. mucilaginosa* was consistent with its lower intrinsic growth rate. *P. melaninogenica* and *S.mitis* reached equilibrium within 0.6 hours of one another despite their different growth rates.

At equilibrium, the community stabilized at 42.9% *S. mitis*, 29.0% *P. melaninogenica*, and 28.1% *R. mucilaginosa*. The numerical dominance of *S. mitis* was consistent with its recipient position of the two strongest facilitative inputs in the network nature (Fig. 1). At 5% O_2_, *P. melaninogenica* acted as the primary donor of facilitative interactions, whereas *S. mitis* was the dominant recipient. Despite their different interaction profiles, *P. melaninogenica* and *R. mucilaginosa* reached similar equilibrium abundances. *P. melaninogenica* received facilitation from *R. mucilaginosa* (α_RP_ = +4.54 × 10^-9^ mL/(CFU ·hr)) but experienced the network’s only competitive interaction from *S. mitis* (α_SP_ = -2.84 × 10^-9^ mL/(CFU ·hr)). In contrast, *R. mucilaginosa* received facilitation from both *P. melaninogenica* and *S. mitis* and experienced no competitive input.

### Identifying parameters that control community composition at 5% O_2_

We used a sensitivity analysis to determine which parameters most predominantly controlled the final composition at 5% O_2_. Using a local sensitivity analysis, we varied one model parameter or starting abundance at a time over a broad range (0.01× to 1000× its fitted value; Fig. 3). This analysis was performed to test how strongly the predicted equilibrium changes when an individual growth rate, self-limitation term, interaction coefficient, or initial abundance is altered. As expected, the final abundance of each species was sensitive to its own intrinsic growth rate and self-limitation coefficient (Fig. 3). These responses spanned four to six orders of magnitude and represented the largest changes observed in the analysis. In contrast, varying the starting abundance of any species from 0.01× to 1000× its fitted value produced no detectable change in the final community composition, as indicated by the flat response across the full perturbation range (Fig. 3). Thus, the modeled equilibrium was insensitive to initial abundance across the full perturbation range at 5% O_2_.

**Figure 3.**
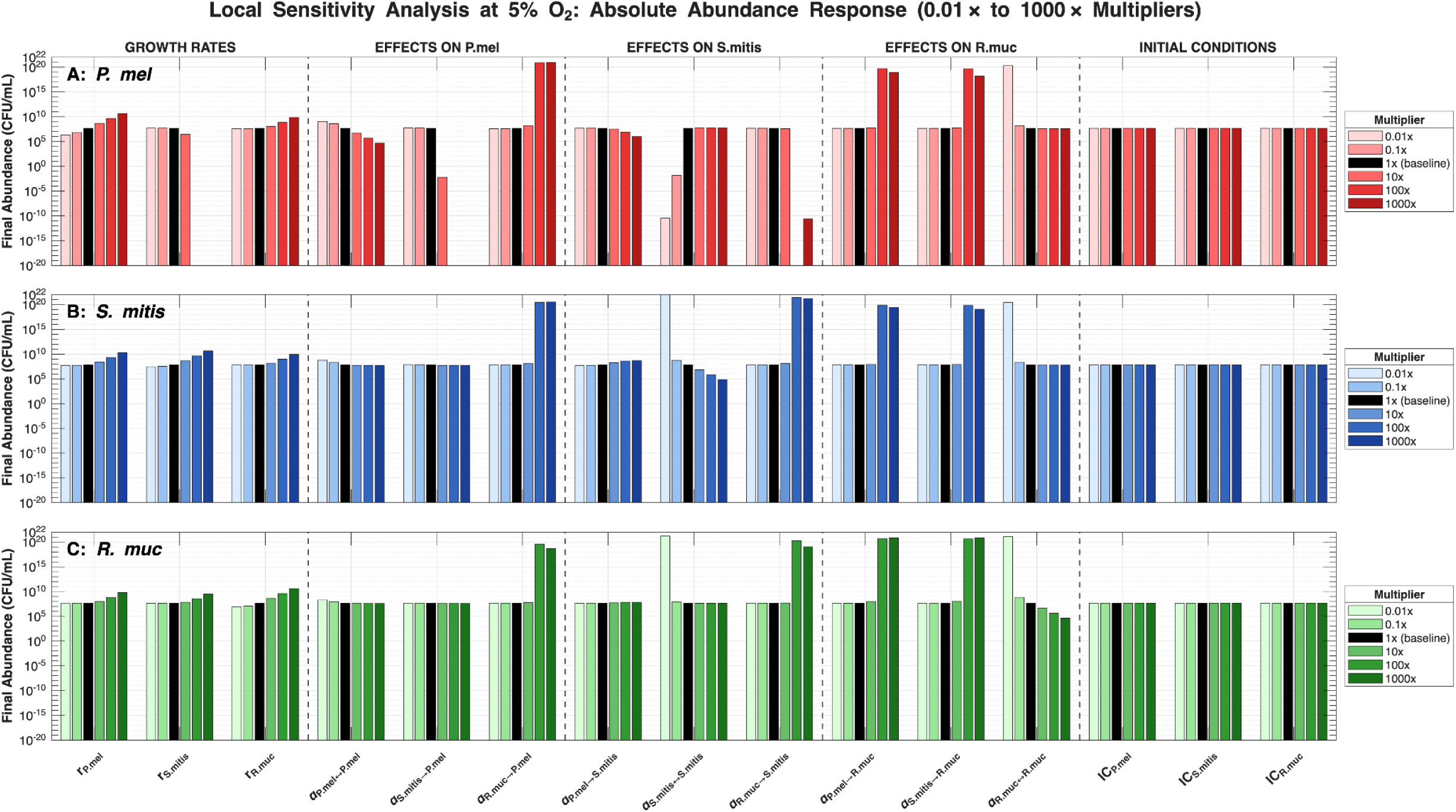
Local sensitivity analysis at 5% O_2_. Final absolute abundance at 50 hours of (A) *P. melaninogenica*, (B) *S. mitis*, and (C) *R. mucilaginosa* after each of 12 model parameters and 3 initial conditions was scaled individually from 0.01× to 1000× its fitted value. All other inputs were held at their fitted values. Parameters are grouped by growth rates, by the species each interaction acts on, and by initial conditions. Black bars marked the fitted baseline. Bars are absent when the final abundance falls below 10^-20^ CFU/mL. Extremely high abundances reflected model behavior under large parameter perturbations and should not be interpreted as biologically expected population sizes.

We next examined whether individual species were especially responsive to parameters associated with other species. *P. melaninogenica* showed a distinct sensitivity profile compared with *S. mitis* and *R. mucilaginosa* (Fig. 3A) in that some parameter changes had the potential to eliminate it from the community. In contrast, no single parameter change could eliminate S. *mitis* and *R. mucilaginosa*. *P. melaninogenica* was sensitive to a number of parameters, including the growth rate and self-interaction term of *S. mitis.* Changes in α_SP_, the only competitive interaction in the 5% O_2_ network, produced particularly large effects on reducing the abundance of *P. melaninogenica*. In contrast, increasing the facilitative interaction α_RP_ by the same multipliers increased *P. melaninogenica* to more than 10^20^ CFU/mL. No other interspecies parameter produced changes of comparable magnitude.*S. mitis* and *R. mucilaginosa* were influenced primarily by their own intrinsic parameters and by selected incoming facilitative interactions. *S. mitis* responded most strongly to its own intrinsic growth rate and self-limitation coefficient, as well as facilitation from *P. melaninogenica* through α_PS_. *R. mucilaginosa* showed a similar pattern, responding primarily to its intrinsic growth rate, self-limitation coefficient, and facilitation from *S. mitis* through α_SR_. Aside from the effect of α_PS_ on *S. mitis*, perturbations to other parameters associated with *P. melaninogenica* produced smaller changes in the abundance of either species (Fig. 3).

Because the local analysis changes one parameter at a time, we also tested whether the same relationships held when many parameters varied simultaneously within a narrower range around their fitted values. In this complementary global sensitivity analysis, all model parameters and initial abundances were perturbed within ±20% using Latin hypercube sampling (Methods). The same overall pattern emerged: each species’ own growth rate and self-limitation coefficient showed the strongest association with equilibrium composition, whereas initial abundances showed negligible association with the final abundance of any species (|⍴| < 0.02) (Fig. S4).

### O_2_-dependent changes in community dynamics and interaction structure

We then extended the same parameterization and simulation approach to 0% and 21% O_2_ to examine how changes in species growth and interspecies interactions reshape community behavior across O_2_ conditions. The inferred parameter sets differed substantially in both interaction magnitude and direction (Fig. 4). At 0% O_2_, intrinsic growth rates decreased for all three species relative to 5% O_2_. The largest reduction occurred in *R. mucilaginosa*, whose growth rate fell to 32% of the 5% O_2_ value, whereas the growth rates of *P. melaninogenica* and *S. mitis* decreased to 65% and 69%, respectively. More pronounced changes in the interaction structure emerged at 21% O_2_. The magnitude of α_PP_ increased approximately sixfold, corresponding to a reduction in the carrying capacity of *P. melaninogenica* from 4.75 × 10^7^ to 8.15 × 10^6^ CFU/mL. The facilitative effect of *P. melaninogenica* on *S. mitis* (α_PS_) also increased markedly. In contrast, the interactions acting on *P. melaninogenica* change both in magnitude and direction. α_SP_ shifted from a competitive interaction at 5% O_2_ to a small facilitative effect at 21% O_2_, whereas α_RP_ shifted from facilitation to weak competition. Together, these changes showed that O_2_ altered not only species-specific growth but also which species supported or suppressed one another within the community.

**Figure 4.**
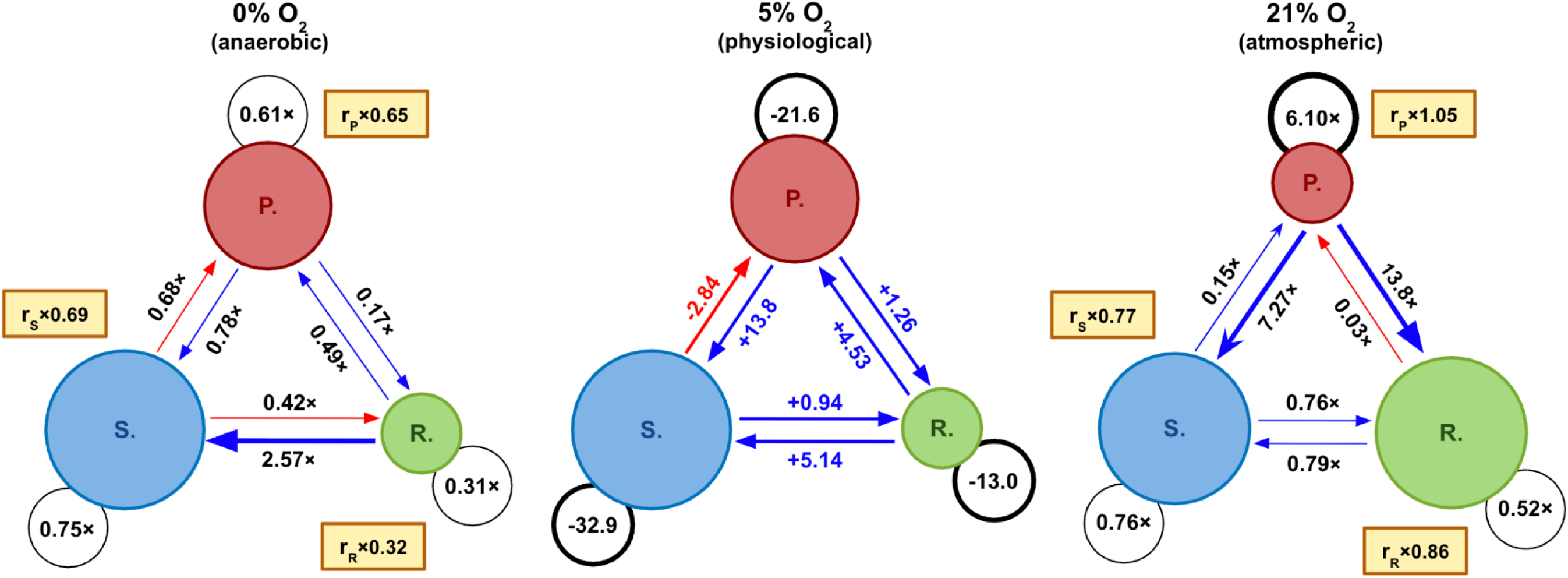
Interaction network reorganization across oxygen conditions. The 5% O_2_ network (center) shows fitted coefficients in units of 10^-9^ mL/(CFU ·hr). Coefficients in the 0% and 21% O2 networks are expressed as multiples of their corresponding 5% O_2_ magnitudes. Blue and red colors indicate facilitation and competition, respectively. Arrow and loop thickness scale with the coefficient magnitude. Boxes indicate growth-rate multiples relative to 5% O_2_, and node size represents the final abundance magnitude of each species. At 21% O_2_, outgoing coefficients from *P. melaninogenica* increase seven to fourteenfold, whereas those acting on *P. melaninogenica* decrease to near zero.

Despite these parameter shifts, all three modeled communities reached stable coexistence within the 50-hour simulation window (Fig. 5). No species was driven to extinction, and no runaway dynamics emerged. At 0% O_2_, equilibrium composition changed only modestly relative to 5% O_2_. *P. melaninogenica* remained near its 5% O_2_ abundance at 28.9% (Δ = -0.1%). *S. mitis* increased to 49.9% (Δ = +7.0%), and *R. mucilaginosa* decreased to 21.2% (Δ = -6.9%). This shift was substantially greater at 21% O_2_. *P. melaninogenica* decreased sharply to 4.3% (Δ = -24.7%), while *S. mitis* and *R. mucilaginosa* increased to 48.2% (Δ = +5.3%) and 47.5% (Δ = +19.4%), respectively.

**Figure 5.**
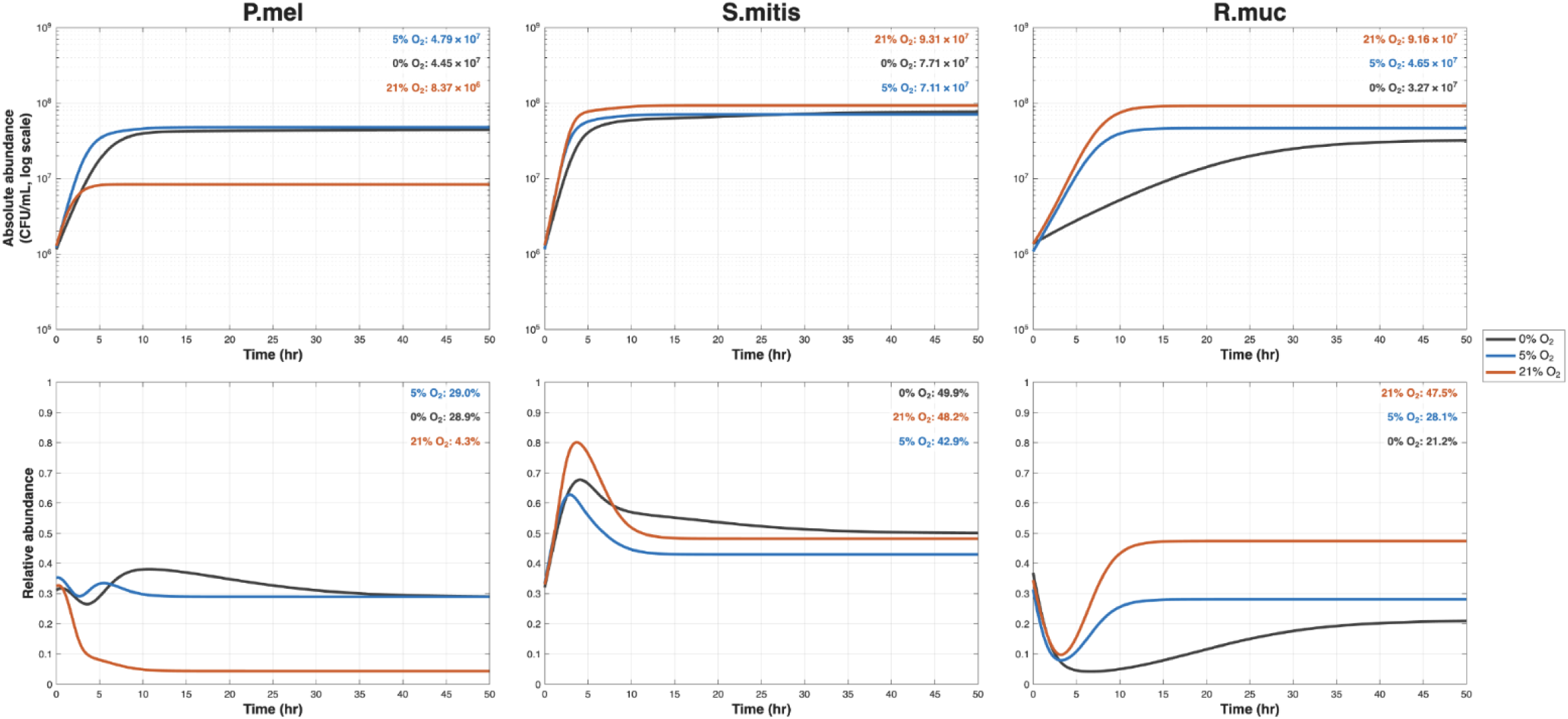
Species-specific dynamics across oxygen conditions. Simulated trajectories of the three-species community obtained from numerical integration of the gLV system using parameters reported in Table S1. Each column represents one species across three oxygen conditions: 0% O_2_ (black), 5% O_2_ (blue), and 21% O_2_ (orange). (A-C) Absolute abundance (CFU/mL, log-scale) over 50 hours. (D-F) Relative abundance (fraction of total community biomass) over 50 hours. Equilibrium values at each condition are shown in the upper right of each panel and ordered from highest to lowest abundance. Initial abundances were set to the measured monoculture inocula (approximately 1.1 × 10^6^ CFU/mL per species). *P. melaninogenica* reaches similar equilibrium abundances at 0% and 5% O_2_ but decreases to approximately 8.4 × 10^6^ CFU/mL and 4.3% of the community at 21% O_2_. *R. mucilaginosa* converges more slowly at 0% O_2_ and reaches a lower equilibrium abundance than at 5% or 21% O_2_. *S. mitis* reaches similar equilibrium abundances across all three oxygen conditions.

Thus, *S. mitis* remained numerically dominant at 0% and 5% O_2_, whereas the 21% O_2_ community approached near-equal representation of *S. mitis* and *R. mucilaginosa* as *P. melaninogenica* became a minor community member.

Community biomass also exceeded the summed monoculture carrying capacities under all three O_2_ conditions. The community-to-monoculture biomass ratio increased from 1.19-fold at 0% O_2_ to 1.30-fold at 5% O_2_, and 1.71-fold at 21% O_2_ (Fig. 5). The largest community biomass surplus occurred at 21% O_2_, even though *P. melaninogenica* was least abundant.

### O_2_-dependent dynamics and network reorganization at 21% O_2_

The community stabilized on similar timescales at 5% O_2_ and 21% O_2_, but it was considerably slower at 0% O_2_. At 5% O_2_, all three species entered their t_95_ bands between 9.0 and 11.1 hours. Stabilization was similar at 21% O_2_ with t_95_ values ranging from 10.8 to 11.5 hours. In contrast, the 0% O_2_ community stabilized much more slowly: *S. mitis* reached t_95_ at 24.1 hours, *P. melaninogenica* at 32.7 hours, and *R. mucilaginosa* at 38.1 hours (Fig. 6). The order in which species stabilized also changed across O_2_ conditions. *R. mucilaginosa* was the last species to settle at 0% and 5% O_2_. However, *P. melaninogenica* became the slowest species to stabilize at 21% O_2_ as its final relative abundance fell well below those of the other two species.

**Figure 6.**
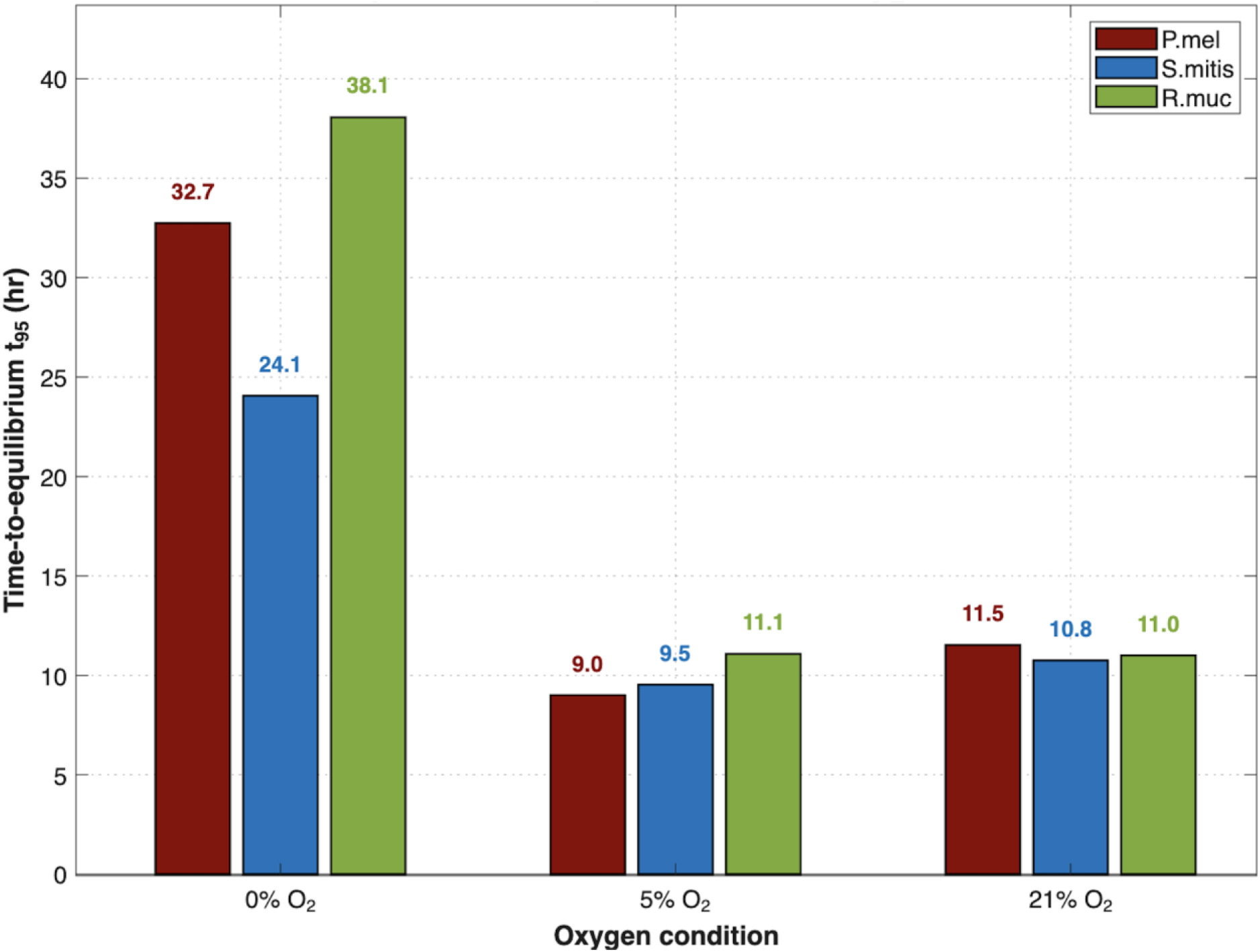
Time to equilibrium across oxygen conditions. Time for each species to enter and remain within 5% of its final relative abundance (t_95_). Communities at 5% and 21% O_2_ settle within approximately 12 hours. At 0% O_2_ all three species settle more slowly, between 24 and 38 hours. The last species to settle changes with oxygen: *R. mucilaginosa* at 0% and 5% O_2_, *P. melaninogenica* at 21% O_2_.

Interestingly, at 21% O_2_, the interaction network became strongly asymmetric around *P. melaninogenica* (Fig. 4). Its outgoing facilitative interactions reached their largest magnitudes across the three oxygen conditions, whereas interactions directed toward *P. melaninogenica* became very small. No other interspecies coefficients reached comparable magnitudes. This pattern suggested that *P. melaninogenica* could exert a strong influence on its neighbors despite its low equilibrium abundance.

We therefore examined whether perturbing the outgoing interactions of *P. melaninogenica* altered community composition. Sensitivity analysis at 21% O_2_ showed that *S. mitis* and *R. mucilaginosa* remained highly responsive to ɑ_PS_, even though *P. melaninogenica* comprised only 4.3% of the community (Fig. S1B). We then varied ɑ_PS_ from 500% to -100% of its fitted value while holding all other parameters constant. The two neighboring species responded in opposite directions and reversed their relative ranking across the sweep. *S. mitis* decreased from 67% of the community at 500% to 22% at -100%, whereas *R. mucilaginosa* increased from 30% to 71% over the same range (Fig. 7). Thus, a single interaction originating from the least abundant species strongly influenced which of its two partners dominated the community.

**Figure 7.**
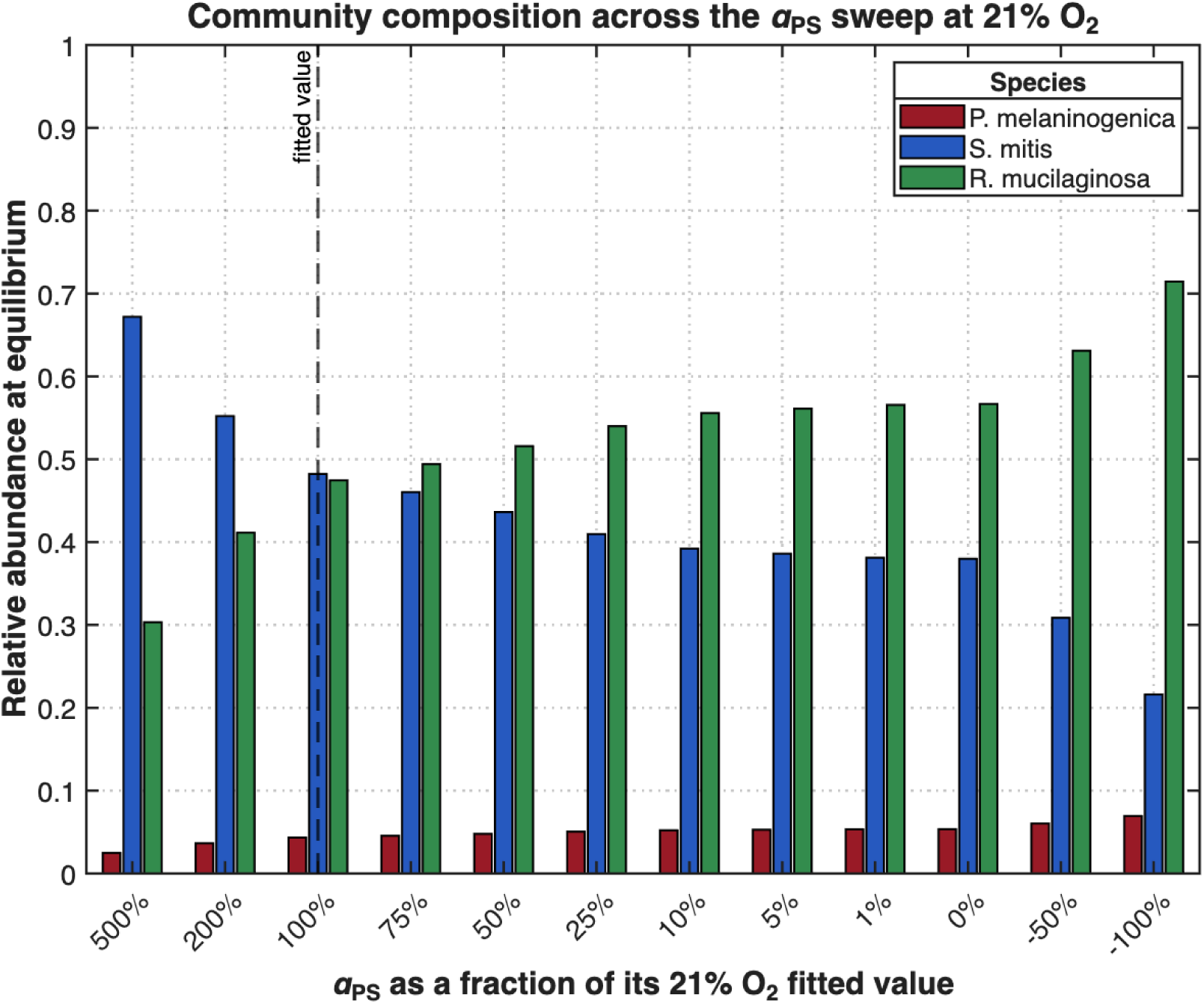
A single interaction coefficient from *P. melaninogenica* determines which partner dominates at 21% O_2_. Equilibrium relative abundance is shown as α_PS_, the effect of *P. melaninogenica* on *S. mitis*, was scaled from 500% to - 100% of its fitted value with all other parameters held constant. Negative values reverse the sign of the interaction. The dashed line marks the fitted value, where *S. mitis* and *R. mucilaginosa* hold nearly equal shares. Strengthening α_PS_ favors *S. mitis*, while weakening or reversing it favors *R. mucilaginosa*. The full sweep, including α_PR_ and both coefficients together, is shown in Fig S5.

Despite these large shifts in its neighbors, the absolute abundance of *P. melaninogenica* changed by less than 8% across the ɑ_PS_ sweep. Sweeping ɑ_PR_ produced a complementary pattern, whereas perturbing both outgoing interactions together yielded a response dominated more strongly by ɑ_PS_ (Fig. S5).

## Discussion

This three-species generalized Lotka-Volterra model provides a quantitative framework for examining the oral-respiratory commensal community of *P. melaninogenica*, *S. mitis*, and *R. mucilaginosa* across an anatomical oxygen gradient. Across the three modeled oxygen conditions, the fitted networks retained several common features: facilitation-predominated, stable three-species coexistence was supported, and community biomass exceeded the sum of monoculture carrying capacities. Within this conserved architecture, however, atmospheric oxygen produced a prominent shift in the roles of *P. melaninogenica* and *S. mitis*. The model also demonstrated the limited dependence of the community on the initial composition of any of the species. Overall O_2_ conditions.

The negligible influence of starting amounts across all three oxygen conditions has implications for how inter-individual variation in microbiome composition may be interpreted. Across the tested range of initial conditions, equilibrium community structure was largely independent of inoculum size, suggesting that stable community states are governed by underlying ecological dynamics rather than by starting abundance. Thus, variation in microbial abundance alone may be insufficient to produce different stable community states when the underlying growth and interaction parameters remain unchanged. This possibility provides one explanation for how individuals may exhibit different abundance profiles while maintaining similar community-level function. Rather than requiring a single canonical composition, a healthy microbiome may occupy a window of ecological states that support stable function. Likewise, merely increasing the abundance of an optimal species via live biotherapeutics or probiotics may not have lasting impacts on community structure. The boundaries of this window and how they shift under microenvironmental or ecological perturbations are questions that this framework helps formalize and that our extended sensitivity analysis begins to address quantitatively (S3 Fig). The significance of this work extends beyond the specific three-species community simulated in the current computational pipeline. The framework provides a quantitative basis for investigating how environmental forces reshape microbe-microbe interactions in host-associated communities.

Within the modeled oral-respiratory commensal community, *S. mitis* combines three convergent properties. The first is numerical dominance. *S. mitis* constitutes the largest fraction of the equilibrium community at both 0% and 5% O_2_. The second is the structural position in the community. *S. mitis* receives the strongest facilitative support from its neighbors. The third is consistent behavior. Among the interspecies coefficients at 0% and 5%, ɑ_SP_ is the only consistently negative coefficient, indicating that *S. mitis* exerts competitive pressure continually on *P. melaninogenica*. These results suggest that the stability of *S. mitis* at atmospheric oxygen may depend more on its own growth and self-limitation than on its modeled effect on *P. melaninogenica*. Prior work has characterized oral commensal *Streptococci* as important gatekeepers of the oral cavity. They can antagonize pathogens through mechanisms including hydrogen peroxide (H_2_O_2_) production, metabolite scavenging, reactive nitrogen intermediates, and bacteriocin production, and can also modulate the host immune response (15). The network inferred here captures an antagonistic interaction that is consistent with one component of this broader gatekeeper concept, although the interaction is directed toward a commensal rather than a pathogen. Because our framework does not incorporate host immune interactions, it addresses only one component of the broader gatekeeper concept.

The role of *P. melaninogenica* in the community was highly dependent on oxygen conditions. Although its abundance declined at 21% O_2_, its outgoing facilitative interactions became unusually strong while the reciprocal interactions acting on it became weak. The resulting network was predominantly asymmetric around *P. melaninogenica*, and the sensitivity and perturbation analyses showed that ɑ_PS_ could strongly influence which of its two neighbors dominated the community. These findings suggest that community abundance and ecological influence need not correspond, particularly when microenvironmental conditions reorganize interaction strengths.The mechanism underlying this asymmetric architecture is not directly accessible from the model output, but two hypotheses are consistent with the observed pattern. The first invokes oxygen-driven shifts in *P. melaninogenica*’s metabolic output. The Duet membrane system measures interactions mediated by diffusible factors, including short-chain fatty acids, signaling molecules, and other secreted metabolites (16, 17). Under sustained oxidative stress at 21% O_2_, *P. melaninogenica*’s metabolism may shift in ways that increase the per-cell output of facilitative metabolites even as its growth is constrained, producing the observed combination of a small standing population and large outgoing influence. The second hypothesis invokes stress-induced production of community-supportive factors. Anaerobes under oxidative challenge, including aerotolerant commensals like *P. melaninogenica*, have been reported to upregulate production of protective compounds including antioxidants and certain secondary metabolites (8, 18). If *P. melaninogenica*’s stress response includes secretion of factors that support *S. mitis* and *R. mucilaginosa*, the asymmetric facilitator signature would reflect a stress-induced metabolic phenotype rather than a baseline metabolic capacity.

Two ecological architectures emerge across the oxygen gradient. Each has a different organizing species. At low oxygen, network influence is concentrated through *S. mitis*, which exhibits the gatekeeper-like role. At atmospheric oxygen, influence is concentrated through *P. melaninogenica*, which becomes an asymmetric facilitator. These architectures are connected by the dual character of *P. melaninogenica*. At low oxygen, the species is suppressed by the gatekeeper-like network. At atmospheric oxygen, it becomes the dominant source of outgoing facilitative influence. This pattern suggests that oxygen-driven changes in its physiology and interaction coefficients govern the transition between the two architectures. Oxygen availability affects more than species abundance. It also changes the distribution of ecological influence within the community

Changes in community network architecture have potential relevance for clinical contexts in which oxygen microenvironments within the respiratory tract vary across airway regions, across disease states, or in response to therapy. Mucus plugging in cystic fibrosis can generate hypoxic regions that resemble the low-oxygen conditions modeled in this study (5). Likewise, chronic obstructive pulmonary produces heterogeneous ventilation and patchy hypoxia across the airways (7). Fibrotic remodeling in idiopathic pulmonary fibrosis can also alter local oxygenation profiles through changes in lung structure and the cellular metabolic processes that respond to altered oxygen availability (6). Supplemental oxygen therapy and mechanical ventilation introduce additional changes in airway exposure that may approach the atmospheric oxygen conditions (21%) used in this study. Altogether these underscore the need to distinguish species abundance from the ecological role that a species may perform with the community in different oxygen conditions.

The current methodological framework imposes additional constraints. The interaction parameters are held constant throughout each simulation, so the framework describes community behavior under fixed conditions at a given oxygen level rather than responses to conditions that change over time. Modeling recovery from perturbation or transitions between oxygen microenvironments would require parameters to vary during the simulation which could be included in future iterations of the model. The three oxygen conditions chosen in this study sample the broader oxygen gradient but leave intermediate states unresolved. In particular, the transition from a gatekeeper-like, *S.mitis*-driven architecture at low oxygen to a *P. melaninogenica*-driven facilitator architecture at atmospheric oxygen occurs somewhere between 5% and 21% O_2_, but the three oxygen conditions tested do not resolve the oxygen concentration at which this transition occurs. Model predictions could also be validated in the future with experimental culture of a three-species community.

This controlled system provides a foundation for testing how specific microenvironmental and ecological factors within the oral-respiratory tract shape community structure and for extending the analysis to more integrative, biologically representative, and clinically relevant systems. Several research directions follow from the scope and limitations of the present framework. Expanding the community to include additional oral and respiratory commensals, such as *Haemophilus*, *Neisseria*, and additional *Streptococcus*, would test whether the architectural patterns identified in the three-species system persist in more complex assemblages. Selected pathogens could also be incorporated to examine how these architectures change under dysbiotic conditions. Additional oxygen conditions between 0% and 21% O_2_ would resolve the oxygen concentration at which the shift from a gatekeeper-driven architecture to a facilitator-driven architecture occurs. Other microenvironmental gradients, such as nutrient availability, pH, and host-derived antimicrobial peptide concentrations, could test whether condition-dependent reorganization of community architecture extends beyond oxygen. For example, applying the same gLV inference and simulation framework to communities cultured under nutrient-poor and nutrient-rich conditions could determine how resource availability reshapes growth, interspecies interactions, and overall community organization. A second direction is to extend the framework to using parameters derived from longitudinal clinical studies, rather than co-culture experiments.

Validation against patient-derived microbiome samples could test whether predicted community architectures under specific oxygen microenvironments correspond to those observed in sputum, bronchoalveolar lavage, or oral samples from clinically well-defined populations.. Reparameterization under clinically relevant perturbations, such as corticosteroid exposure, antibiotic intervention, and mechanical ventilation, could further test whether the architectural transitions identified in the present study extend to disease-associated microenvironments.

The study establishes a quantitative framework for characterizing the ecological architecture of an oral-respiratory commensal community across a physiologically relevant oxygen gradient. The analysis demonstrates that experimentally inferred interaction coefficients can reveal condition-dependent changes in community architecture and generate mechanistic hypotheses for experimental testing. This provides a quantitative basis for investigating how ecological conditions shape stable commensal communities along the oral-lung axis and how their organization may change under disease-associated perturbations (19). Rather than reproducing the full complexity of the airway microbiome, the study defines measurable ecological relationships within a controlled three-species system and establishes a framework that can be extended toward more biologically and clinically representative systems (20).

Our model shows that oxygen availability can reorganize ecological relationships within a defined oral-respiratory commensal community without disrupting coexistence. Across the modeled gradient, facilitation remained a prominent feature, yet the species occupying the most influential position in the network changed. At low O_2_, the community exhibited a gatekeeper-like organization centered on *S. mitis*. At 21% O_2_, this structure weakened and *P. melaninogenica* instead emerged as an asymmetric facilitator that has the lowest abundance share in the community. These two architectures are best viewed as different manifestations of the same O_2_-dependent reorganization rather than as independent phenomena. More broadly, the transition illustrates that changes in microbial community organization may occur through redistribution of interaction strength even when species membership remains unchanged.

The low-O_2_ architecture supports a gatekeeper-like interpretation of *S. mitis* within this three-species system. Its ecological position combined numerical prominence, strong support from neighboring species, and a directional competitive effect on *P. melaninogenica*. This organization is consistent with the broader concept of oral commensal *Streptococci* as ecological gatekeepers, which has been associated with mechanisms such as bacteriocin production, nutrition competition, hydrogen peroxide production, and modulation of neighboring microorganisms (15, 21). Our model captures the net outcome of these interactions but does not identify which of these processes generated the inferred interaction. Therefore, the inferred *S. mitis* pattern should be interpreted as gatekeeper-like behavior within the modeled network rather than evidence for a specific antimicrobial mechanism or broader host-protective function.

The organization of the network changed at 21% O_2_, where *P. melaninogenica* became the dominant source of facilitative influence despite occupying only a small fraction of the equilibrium community. This separation between abundance and influence is one of the more biologically informative features of the model. The lower carrying capacity of *P. melaninogenica* under this condition indicates that atmospheric oxygen constrains the population that can be sustained, yet its effects on neighboring species remains substantial. Thus, ecological importance in the modeled community is not proportional to numerical dominance. The similarity of the two low-O_2_ networks further suggests that the major transition occurs between 5% and 21% O_2_. Because intermediate oxygen concentrations were not examined, whether this reorganization occurs gradually or across a more discrete threshold remains unresolved.

This distinction between abundance and ecological influence also affects how microbiome composition may be interpreted more generally. Sequencing studies commonly emphasize taxa that are enriched, depleted, or numerically dominant, but such measurements do not directly show how strongly one species affects another. In our model, a low-abundance species could retain substantial community-level influence. The sensitivity analyses further showed that equilibrium abundance was influenced most strongly by intrinsic growth and self-limitation, whereas initial species abundances had negligible influence across the tested perturbation ranges (Fig. 3; Fig. S1). The weak dependence on initial abundances further suggests that different starting compositions can converge toward similar modeled community states when the underlying ecological parameters are preserved. This supports the possibility that community function may be maintained across a range of abundance profiles rather than requiring a single canonical composition.

The biological mechanisms underlying the O_2_-dependent reorganization remain unresolved. The Duet membrane system permits exchange of diffusible material without direct cellular contact, so the inferred interactions are likely mediated by mechanisms involving metabolites, secreted factors, or shared nutrient availability (16, 17, 23).

Hydrogen peroxide production by *Streptococci* is one plausible contributor to the *S. mitis* interaction pattern, although its expected increase under aerobic conditions does not align with the weakening of the modeled competitive effect at 21% O_2_ (23). Oxygen-dependent changes in *P. melaninogenica* metabolism provide another testable possibility. Exposure of anaerobic bacteria to oxygen can alter cellular metabolism and activate responses to oxidative stress (18). In this system, the reduced carrying capacity of *P. melaninogenica* together with strong outgoing facilitation could arise if oxidative conditions alter the type or amount of metabolites available to neighboring species. Direct measurements of hydrogen peroxide and metabolic profiling of *P. melaninogenica* supernatant across oxygen conditions would help distinguish among these mechanisms and connect the inferred interaction coefficients to specific biological mechanisms.

An important extension of our framework is its application to sequencing-derived airway microbiome data. The present model was parameterized from absolute abundance measurements obtained under controlled experimental conditions. In contrast, human microbiome studies more commonly provide sequencing counts or relative abundances (24, 25). Therefore, direct application of the current framework to these data would require modification. Compositional extensions of Lotka-Volterra models provide one possible route for adapting the interaction-based framework to sequencing-derived relative abundance data (26). When measurements of total bacterial burden are available, they could also help connect relative sequencing profiles to estimated absolute abundances. Applying an adapted framework to well-characterized airway microbiome cohorts would provide a useful next step for testing whether interaction patterns predicted under controlled oxygen conditions are also detectable in patient-derived communities. Such an analysis could also establish whether the distinction between numerical abundance and ecological influence observed in this study extends to more complex patient-derived communities.

Several limitations should temper interpretation of the present findings. Biological replication was limited to two replicates per condition, which reduces the precision of parameter estimation and limits the strength of quantitative comparisons across oxygen levels. The differences observed at 21% O_2_ were supported across multiple model analyses, but the limited replication prevents firm separation of oxygen-dependent effects from parameter-estimation uncertainty. In addition, the three species were never cultured together experimentally. The simulated three-species dynamics therefore represent an assembled prediction based on monoculture and pairwise coculture measurements rather than a directly validated three-species system. The model also assumes fixed parameters within each oxygen condition and cannot capture transitions between changing oxygen environments. Because only 0%, 5%, and 21% O_2_ were examined, intermediate states along the gradient remain unresolved. Interpretation of the *P. melaninogenica* self-limitation parameter at 21% O_2_ also requires caution because the estimate is influenced by both the lower population supported under that condition and the peak-anchored fitting strategy used for the declining trajectory. Finally, our model does not incorporate host responses or patient-derived measurements, so the inferred architectures should not be interpreted as direct representations of disease-associated airway communities.

Despite these limitations, our study provides an experimentally parameterized framework for examining how environmental conditions alter ecological interaction architecture within a defined oral-respiratory commensal community. The central result is not simply that species abundances differ across oxygen conditions, but that the distribution of ecological influence can change independently of numerical dominance. At low O_2_, *S. mitis* occupies a gatekeeper-like position, whereas at 21% O_2_, *P. melaninogenica* assumes a disproportionate facilitative role despite its low abundance.

Testing additional oxygen concentrations, experimentally validating the three-species community, and mechanistically characterizing candidate interaction mediators will be important next steps. Adapting the framework to sequencing-derived microbiome data could broaden its applicability to existing airway datasets and test whether similar distinctions between numerical abundance and ecological influence occur in more complex human airway communities. Together, these directions provide a path toward understanding how changes in the airway environment alter commensal interactions and how such changes may contribute to respiratory dysbiosis.

## Materials and Methods

### Bacterial species and culture conditions

Three commensal species of the upper respiratory tract were selected for this study. *Prevotella melaninogenica* is an aerotolerant anaerobe associated with the supraglottic, oral, and lung microbiomes (27) and has a recently established capacity to tolerate intermediate oxygen conditions (8). *Streptococcus mitis* is a facultative commensal capable of growth across a range of oxygen levels (9). *Rothia mucilaginosa* is a facultative species commonly found in healthy upper airway and oral communities (28). All three species were obtained from the American Type Culture Collection (ATCC, Manassas, VA, USA): *P. melaninogenica* (ATCC 25845), *S. mitis* (ATCC 49456), and *R. mucilaginosa* (ATCC 25296). They were cultured in Brain Heart Infusion (BHI) broth (Anaerobe Systems, Morgan Hill, CA, USA, catalog number AS-872). Experiments were conducted at three oxygen conditions covering the anatomical gradient of the airway: 0% O_2_ in an AS-500 anaerobic chamber (Anaerobe Systems, Morgan Hill, CA, USA), 5% O_2_ in a Hypoxic Glove Box (Coy Laboratory Products, Grass Lake, MI, USA), and 21% O_2_ in a standard laboratory incubator at 37℃ in room air. The 5% O_2_ condition falls within the physiologically relevant range of 1 to 6% observed in mammalian tissues (4), and is relevant to the respiratory microenvironment where regional oxygen levels span from atmospheric near the alveolar surface to near-anoxic in mucus-plugged airway regions (1). The 0% and 21% O_2_ conditions represent the extreme endpoints tested and were included to characterize community behavior under anaerobic and atmospheric oxygen conditions.

### Duet Membrane Coculture Experimental Design

Pairwise interactions were profiled using a coculture Duet Well System (Cerillo, Inc., Charlottesville, VA, USA, catalog number CCU-1000), which consists of adjacent wells separated by a 0.2-µm membrane. This configuration permits exchange of diffusible factors, including secreted metabolites and signaling molecules, while preventing direct cell-to-cell contact. Interaction effects measured with this system represent diffusible-factor-mediated ecological relationships rather than contact-dependent interactions.

For each species pair, monoculture controls were established for both species alongside a coculture condition in which the two species were grown in adjacent wells separated by the membrane. The three species pairs comprised *P. melaninogenica* with *S. mitis*, *S. mitis* with *R. mucilaginosa*, and *R. mucilaginosa* with *P. melaninogenica*, thereby covering all pairwise relationships in the three-species community. Each pairwise comparison provides two directional interaction terms, yielding the six interspecies interaction coefficients required for the three-species gLV model.

Bacterial growth was monitored via OD600 at regular intervals over 48 hours using a Cerillo Alto microplate reader (Cerillo, Inc., Charlottesville, VA, USA, catalog number ALT-1600). Two biological replicates were collected for each monoculture and coculture condition.

### OD600 to CFU/mL Conversion

Raw OD600 readings were converted directly to CFU/mL without subtraction of the BHI background. This approach avoids dependence on a single subtraction constant that has not been established for this experimental system. Converted CFU/mL values were obtained from an empirical calibration curve derived from plate count measurements:

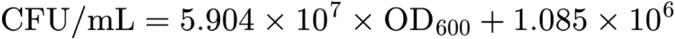

This calibration curve was applied uniformly across all species. Negative OD600 readings attributed to instrument noise at low cell densities were not observed in the 5% O_2_ dataset, and no clipping was applied to the raw measurements before conversion.

### Logistic Growth Model Fitting

Monoculture and coculture time series data were fitted independently to a single-species logistic growth model (29):

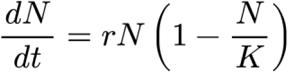

In this expression, N is abundance in CFU/mL, r is the intrinsic growth rate (hr^-1^), and K is the carrying capacity (CFU/mL). Three parameters, r, K, and N_0_, were estimated for each replicate. The fitting was performed independently for each replicate before any averaging across replicate. Parameter estimation used nonlinear least squares (MATLAB lsqcurvefit function) within the MultiStart framework. Fifty random starting values were drawn from within the bounded parameter space to reduce sensitivity to initial conditions and the likelihood of convergence to local minima. The intrinsic growth rate was bounded between 0 and 2 hr^-1^. The carrying capacity was bounded by the minimum and maximum CFU/mL values observed across the time series. The initial abundance was bounded between 0.5 and 2 times the mean of the CFU/mL values at t = 0 across replicates.

Monoculture logistic fits provided the species-specific parameters r and K, from which the self-limitation coefficient ɑ_ii_ = -r/K was computed. The parameters r, K, and ɑ_ii_ define the species’ intrinsic growth dynamics in the gLV framework and provide the basis for deriving the interspecies interaction coefficients. Coculture logistic fits provided a different quantity, the coculture equilibrium abundance (N_i_^co^), defined as the fitted K from the coculture time series. N_i_^co^ enters the Gause formula for interspecies coefficient calculation (30). The comparison between the coculture equilibrium abundance and the monoculture carrying capacity (K_i_) captures the net effect of the neighbor species on species’ steady state abundance. A reduced N_i_^co^ indicates competitive suppression by the partner, while an elevated N_i_^co^ reflects facilitative enhancement.

Internal consistency of the inferred parameter set was verified by integrating the assembled three-species gLV model to equilibrium at each oxygen condition. At equilibrium, the gLV system satisfies the community equilibrium condition.

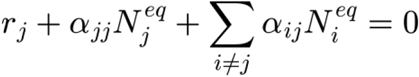

The simulated steady-state composition satisfied this condition for all species at all three oxygen conditions, with per-capita residuals (|dN/dt|/N) orders of magnitude below all characteristic growth rates (Table S1). Each parameter set was further checked for sign robustness by recomputing every interaction coefficient across all combinations of replicate logistic fits. The quantitative sign of each interaction was recorded to assess stability across replicate fits.

### Methodological Extensions for 0% and 21% O_2_

Anaerobic monoculture and coculture data were acquired across three separate Duet experiments rather than a single combined plate. Experiment A characterized the *P. melaninogenica* and *S. mitis* pair, Experiment B characterized the *S. mitis* and *R. mucilaginosa* pair, and Experiment C characterized the *R. mucilaginosa* and *P. melaninogenica* pair. Each experiment included monoculture controls for both species and a coculture maintained for 48 hours in BHI broth at 0% O_2_. Logistic fitting and Gause derivation of the interspecies interaction coefficients followed the procedure described for 5% O_2_. For each species appearing in two pairings, the intrinsic growth rate (r), carrying capacity (K), and self-limitation coefficient (ɑ_ii_) were averaged across the two experiments in which the species appeared. Interspecies interaction coefficients are specific to each species pairing and were taken from the single experiment in which each pair was tested. The complete 0% O_2_ parameter set is reported in Table S1.

Aerobic data at 21% O_2_ were acquired from a single Duet experiment with the same experimental architecture as the 5% O_2_ dataset. The growth trajectories differed among species and conditions. Some curves showed growth followed by sustained saturation, whereas others showed an initial peak followed by a transient decline and subsequent recovery. The *P. melaninogenica* monoculture and both *P. melaninogenica* cocultures exhibited a distinct trajectory characterized by growth to an initial peak followed by a sustained decline across the remaining time course (Fig. S6). This post-peak decline was consistent with the observed apparent cell-death trend for *P. melaninogenica* under atmospheric oxygen conditions. Because the logistic model describes growth toward a carrying capacity and does not account for a subsequent decline in abundance, the post-peak portion of these curves was excluded from the logistic fits.

Fitting at 21% O_2_ was performed on a per-curve basis according to the observed growth trajectory. Curves that exhibited growth followed by sustained saturation or a transient decline followed by recovery were fitted using the full 48-hour time series.

Curves with a defined post-peak decline were fitted using the portion of the time series preceding the first detected peak. The first detected peak was used as the truncation point because it marked the highest observed abundance before the subsequent decline. This approach retained the growth phase used to estimate the logistic parameters while excluding the subsequent decline from the growth-only model. The criterion for peak-anchored fitting applied to the *P. melaninogenica* monoculture, coculture with *S. mitis*, and coculture with *R. mucilaginosa*. The detected truncation points occurred at 9.0 hours for the *P. melaninogenica* monoculture, 4.9 hours for the coculture with *S. mitis*, and 7.4 hours for the coculture with *R. mucilaginosa*. All other 21% O_2_ curves were fitted using the standard full-time-series procedure.

The peak-anchored fitting strategy affects the interpretation of the resulting *P. melaninogenica* parameters at 21% O_2_. The estimated carrying capacity represents the population abundance supported by the pre-decline growth trajectory rather than the lower abundances observed after the onset of the decline. Because the self-limitation coefficient is calculated as ɑ_PP_ = -r/K, the fitted r and K values jointly determine the resulting magnitude of ɑ_PP_. The reported ɑ_PP_ at 21% O_2_ reflects the parameter estimates obtained from the pre-decline growth phase and biological trajectory observed under atmospheric oxygen conditions.

The *P. melaninogenica* versus *R. mucilaginosa* pairing was supplemented with an additional Duet experiment. In the original 21% O_2_ Duet, two *P. melaninogenica* coculture replicates did not reproduce the characteristic growth-to-peak followed by sustained decline observed in the other 21% O_2_ *P. melaninogenica* cultures and were excluded before fitting, leaving a single retained replicate for that pairing. A second Duet experiment using the same experimental architecture was subsequently conducted under identical 21% O_2_ conditions to repeat the *P. melaninogenica* and *R. mucilaginosa* pairing. The retained replicate from this supplementary experiment was fitted using the same per-curve strategy, with peak-anchored or full-time-series fitting applied according to the observed trajectory. Its logistic parameters were then averaged with those from the retained replicate in the original experiment to provide two replicate fits for *P. melaninogenica*-*R. mucilaginosa* pairing. These averaged parameters were used in the Gause derivation to calculate the final 21% O_2_ interaction coefficients ɑ_PR_ and ɑ_RP_ reported in Table S1.

### Three-Species gLV Simulation

Community dynamics were simulated using the three-species gLV system (10A, 11A). Interaction coefficients are reported using an actor-first indexing convention, such that ɑ_ij_ denotes the effect of species i on species j. This convention was applied consistently throughout the model equations and all reported interaction coefficients, including those in Table S1.

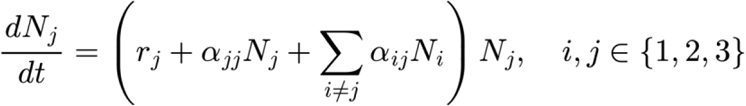

In the gLV system, the indices i and j each range from 1 to 3 and correspond to the three species in the modeled community. For a given focal species j, N_j_ represents its abundance in CFU/mL, r_j_ is its intrinsic growth rate, and ɑ_jj_ is its self-limitation coefficient. Each interspecies interaction term ɑ_ij_N_i_ represents the effect of species i on focal species j scaled by the abundance of species i. The summation combines the contributions from the other two species in the community, excluding the focal species itself. The quantity within parentheses represents the net per-capita growth rate of species j, which is multiplied by N_j_ to determine its rate of change over time.

The ODE system was integrated using the MATLAB ode15s solver, which is appropriate for stiff systems that may arise when interaction terms are large relative to growth rates (31). Non-negativity of species abundances was enforced using the solver’s NonNegative option. Relative and absolute tolerances were both set to 10^-10^ to obtain high-precision numerical solutions for the equilibrium analyses. Initial conditions for each species were set to the measured mean CFU/mL values at t = 0 from the monoculture time series. The system was integrated from t = 0 to t = 100 hours to verify convergence to equilibrium across all three oxygen conditions. At 5% and 21% O_2_, all three species entered their t_95_ bands within approximately 13 hours, whereas at 0% O_2_, the slowest-converging species, *R. mucilaginosa*, required nearly 40 hours to enter its t_95_ band. Thus, the 100-hour integration provided more than 60 hours beyond the latest t_95_ value for confirming equilibrium convergence. For presentation of the community trajectories in the Results and figures, the first 50 hours of each simulation were shown because all species had reached their t_95_ bands within that interval.

Time to equilibrium was measured for each species using the t_95_ metric. The t_95_ metric was defined as the earliest time at which the species’ relative abundance entered and remained within 5% of its final equilibrium value. The 5% threshold was selected to account for both transient overshoot and slow late-stage convergence.

### Global Sensitivity Analysis

Global sensitivity analysis quantified how each of the 15 model inputs (3 growth rates, 3 self-limitation coefficients, 6 interspecies interaction coefficients, and 3 initial conditions) was associated with equilibrium community composition under simultaneous perturbation of all inputs (32). Latin Hypercube Sampling (LHS) was performed with 10,000 samples per oxygen condition (33). For each sample, all 15 inputs were independently drawn from uniform distributions centered on the fitted baseline value of the parameter and spanning ±20% of each baseline. The ±20% range was selected as a moderate perturbation that provided sufficient variation across the sampled parameter space to resolve rank-order relationships while remaining close to the fitted baseline.

Each LHS sample generated a complete 15-element input vector, which was used to integrate the gLV system to t = 50 hours under the same solver and tolerance settings described for the community simulation. The relative abundance of each species at t = 50 hours was recorded as the outcome variable. Spearman rank correlations were calculated between each input parameter and the final relative abundance of each species across the 10,000 simulations. Spearman correlation was used rather than Pearson correlation to capture monotonic relationships without assuming linearity (32). Statistical significance was evaluated at α = 0.05 and results were summarized using *P* < 0.001, *P* < 0.05, and *P* < 0.01 thresholds. LHS sampling, ODE integration, and Spearman rank correlation analysis were performed in MATLAB using the Statistics and Machine Learning Toolbox. The random number generator was seeded with a fixed integer before LHS sampling to ensure exact reproducibility across runs of the analysis script. The procedure was applied independently at each oxygen condition using the corresponding fitted parameter set as the baseline to allow a direct comparison of parameter sensitivity patterns across conditions.

### Local Sensitivity Analysis

Local sensitivity analysis probed model behavior under one-at-a-time parameter perturbations across ranges substantially wider than those used in the global analysis. Three complementary sweeps were performed, and each targeted a different aspect of model response.

The first sweep examined the six interspecies interaction coefficients (Fig. S2). Each coefficient was varied individually across 17 values from -4|ɑ_ij_| to +4|ɑ_ij_|, including zero. All other parameters were held at their fitted baseline values. The ±4× range was selected as a stress test covering interaction strengths well beyond the fitted baseline system. Zero was included to capture the transition between positive and negative interaction effects.

The second sweep examined the two outgoing interactions from *P. melaninogenica* at 21% O_2_. ɑ_PS_ and ɑ_PR_ were independently scaled from -100% to 500% of their fitted values while all other parameters were held constant. The two coefficients were also varied simultaneously across the same range to assess their combined effects on equilibrium community composition. A scaling value of 100% represented the fitted value, 0% removed the interaction, and negative values reversed the interaction sign. Final absolute and relative abundances were recorded at equilibrium.

The third sweep quantified absolute abundance rather than relative composition. Each of the 15 inputs was scaled by multiplicative factors of 0.01, 0.1, 1, 10, 100, and 1000 times its baseline value. These factors covered five orders of magnitude, and the unperturbed baseline corresponded to the unit multiplier. Every input-and-multiplier combination was integrated to equilibrium, and the final absolute abundance of each species was recorded. This allowed potential extreme outcomes, including extinction and runaway high-abundance, to be examined across the full perturbation range. All local sensitivity simulations used the same ODE solver and tolerance settings described for the community simulation. Non-converged simulations were assigned missing values and excluded from the corresponding figures.

### Computational Environment and Code

All analyses were performed in MATLAB R2026a. Parameter estimation used the Optimization Toolbox and Global Optimization Toolbox for the Isqcurvefit and MultiStart routines. The Statistics and Machine Learning Toolbox provided LHS and Spearman’s rank correlation analysis. The gLV ODE system was integrated with the ode15s stiff solver at relative and absolute tolerances of 10^10^. All MATLAB scripts used for the analyses and generated figures supporting the findings of this study are available online.

## Funding

This work was supported by NIH grants T32GM15058 (K.A.) and 2T32GM141746 (S.B.), and the Bold Challenges Program at the University of Michigan (S.B., S.P., K.A., A.K., and Y.H.).

## List of Supp. Figures

**Fig. S1.**
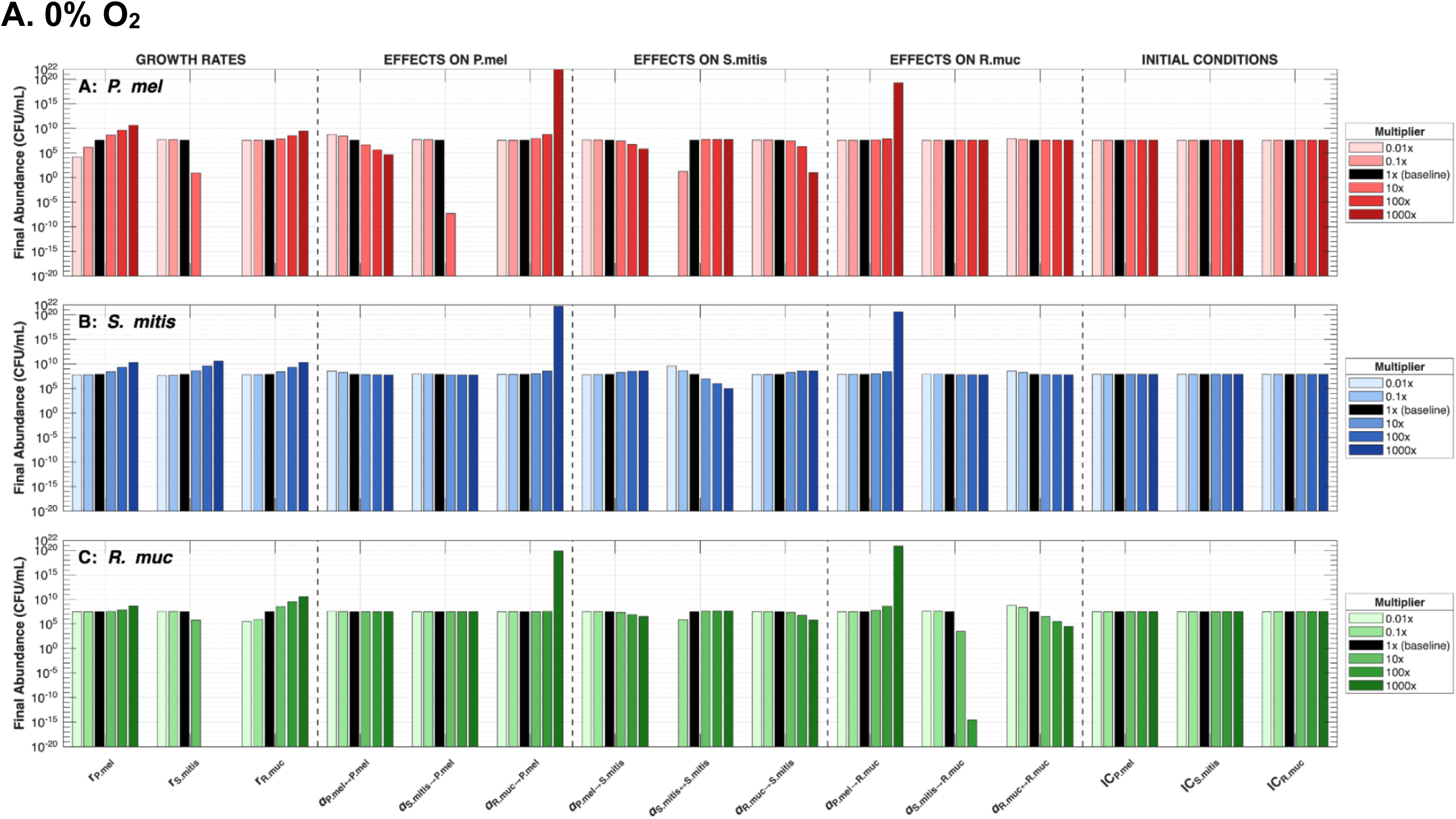
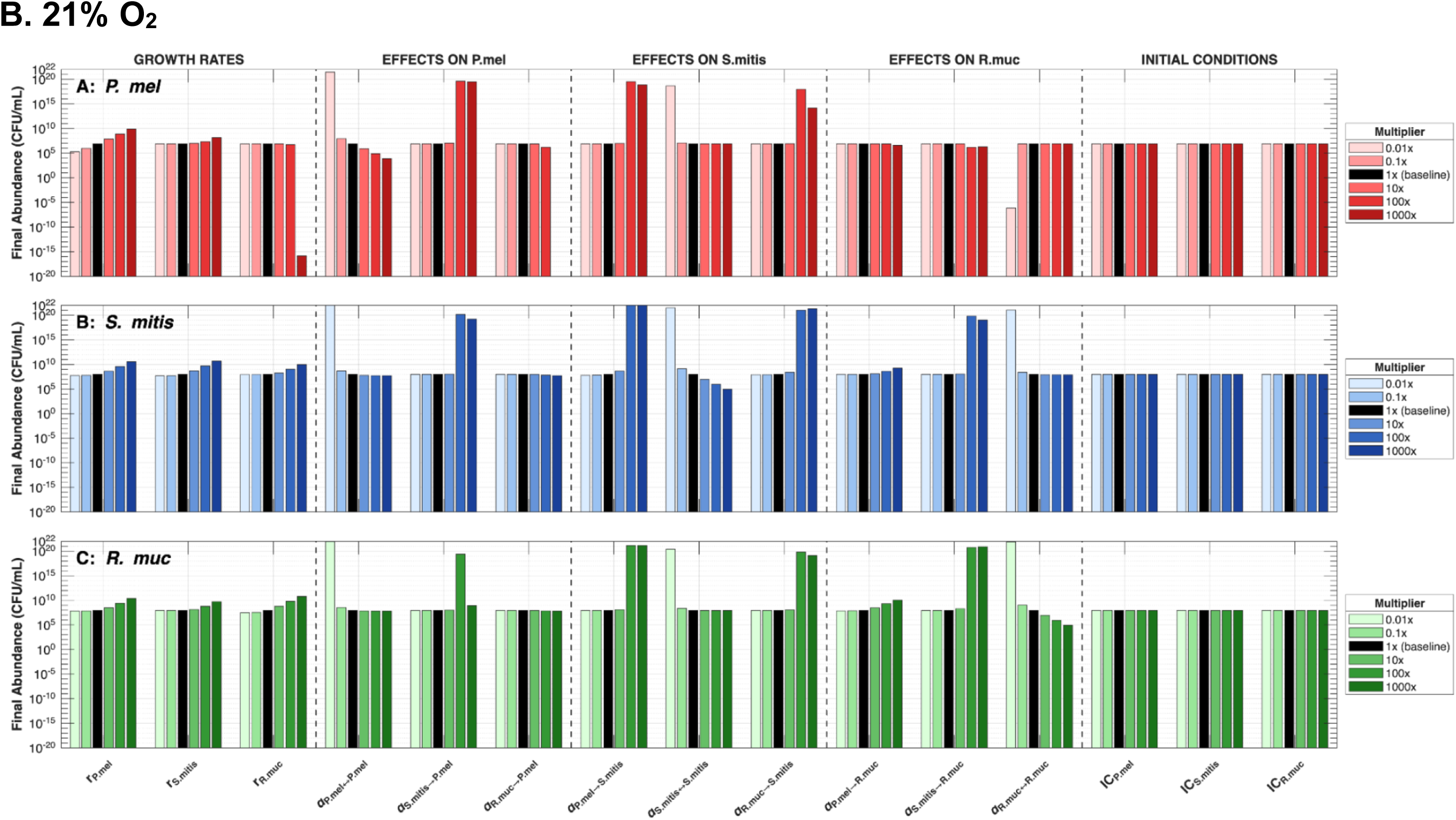
Local sensitivity analysis at 0% and 21% O_2_. (A) 0% O_2_. (B) 21% O_2_. Layout and procedure as in Figure 3. Final absolute abundance of each species was evaluated after independently scaling each of the 12 model parameters and 3 initial conditions from 0.01× to 1000× their fitted values. All other values were held at their fitted values. Black bars indicate the fitted baseline. No bar is shown for abundances below 10^-20^ CFU/mL. Abundances outside the physiological range show model behavior under extreme parameter perturbations rather than predicted population sizes.

**Fig. S2.**
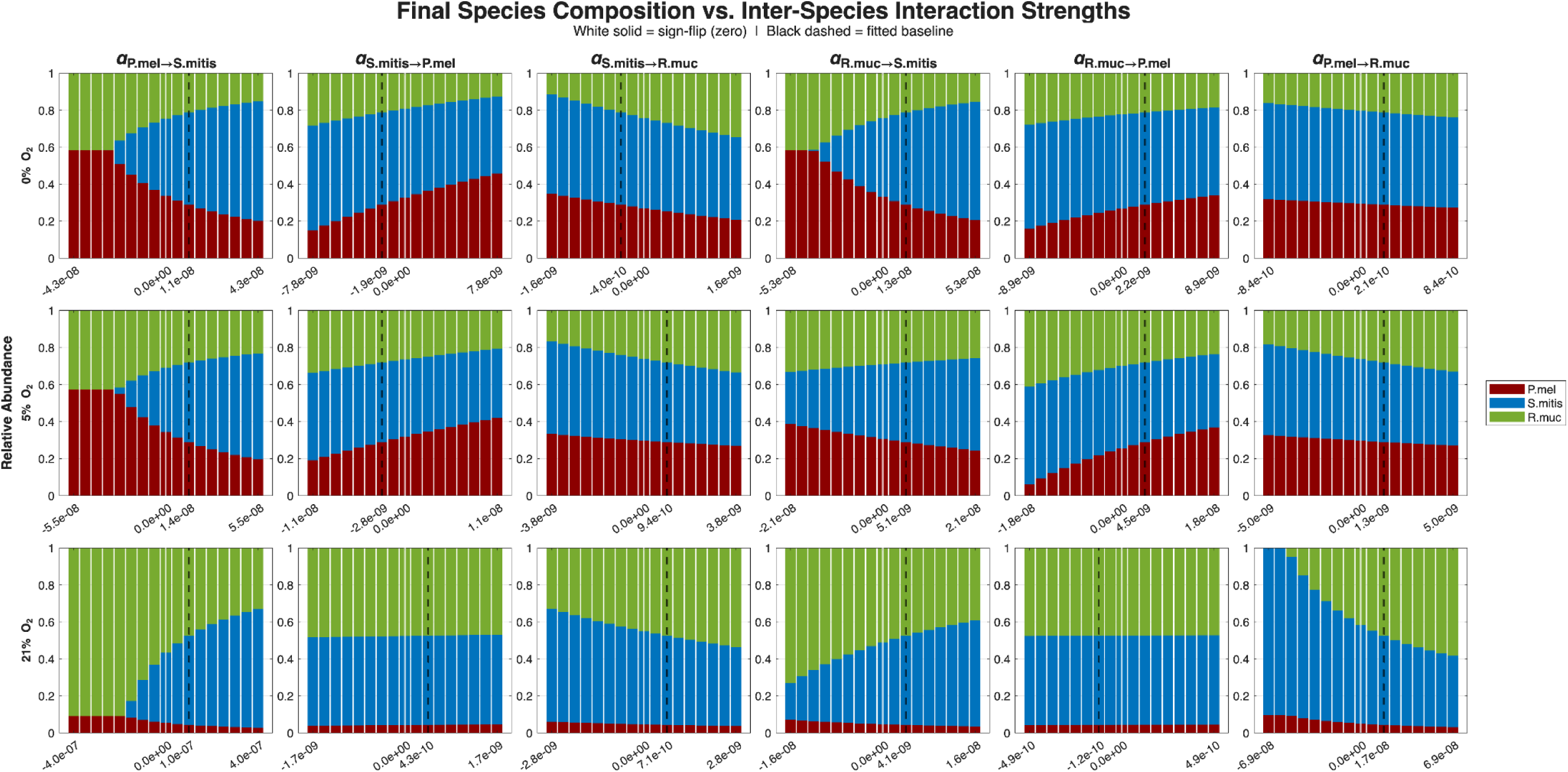
Interspecies interaction sign-flip sweeps across oxygen conditions. Each of the six interspecies interaction coefficients (ɑ_PS_, ɑ_SP_, ɑ_SR_, ɑ_RS_, ɑ_RP_, ɑ_PR_) was independently swept across 17 values ranging from -4× to +4× its fitted magnitude. This range includes zero and captures both the fitted interaction sign and its reversal. Stacked bars show equilibrium relative abundance of *P. melaninogenica* (red), *S. mitis* (blue), and *R. mucilaginosa* (green). The rows correspond to oxygen conditions, and the columns correspond to the swept coefficient. The dashed black lines indicate the fitted parameter value, and the white lines indicate zero.

**Fig. S3.**
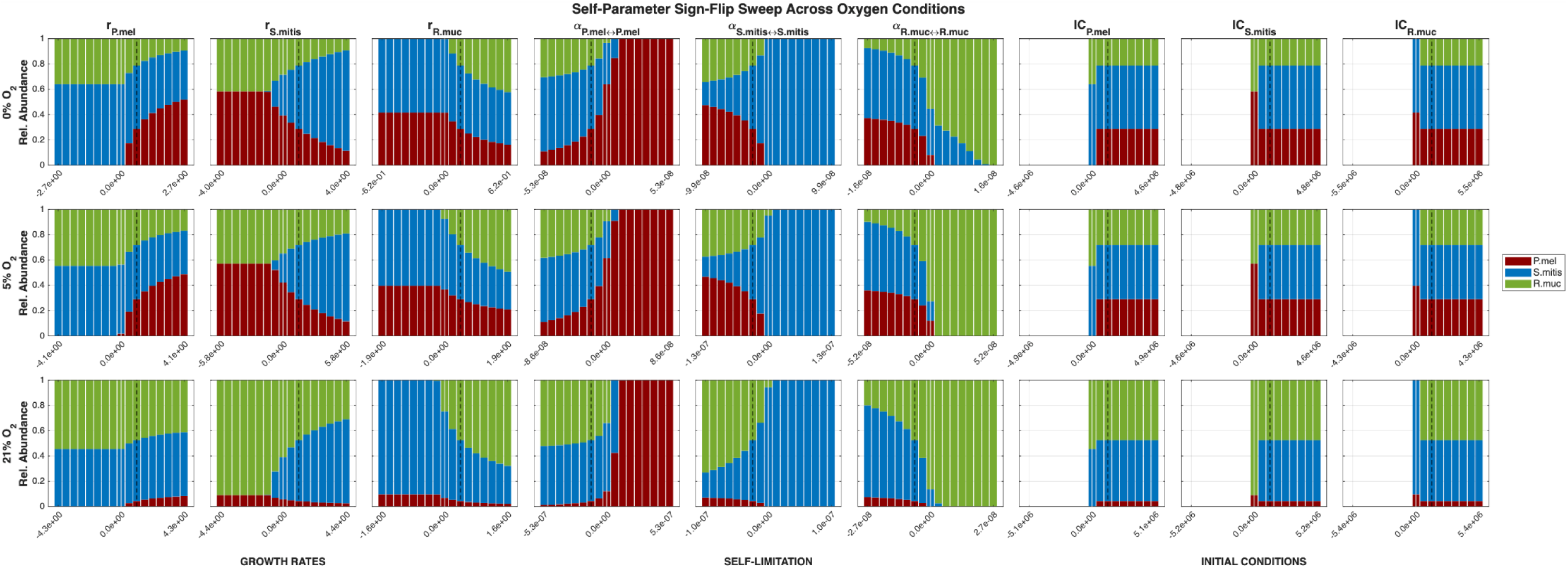
Self-parameter sign-flip sweeps across 0%, 5%, and 21% O_2_. Each self-parameter was swept independently from -4× to +4× its fitted value. Parameters include intrinsic growth rates (r_P_, r_S_, r_R_), self-limitation coefficients (ɑ_PP_, ɑ_SS_, ɑ_RR_), and initial conditions (IC_P_, IC_S_, IC_R_). Equilibrium community composition is shown as stacked bars for *P. melaninogenica* (red), *S. mitis* (blue), and *R. mucilaginosa* (green). The rows correspond to oxygen conditions. The columns are grouped by growth rates, self-limitation coefficients, and initial conditions. The dashed black lines indicate the fitted parameter value. The white lines indicate zero.

**Fig. S4.**
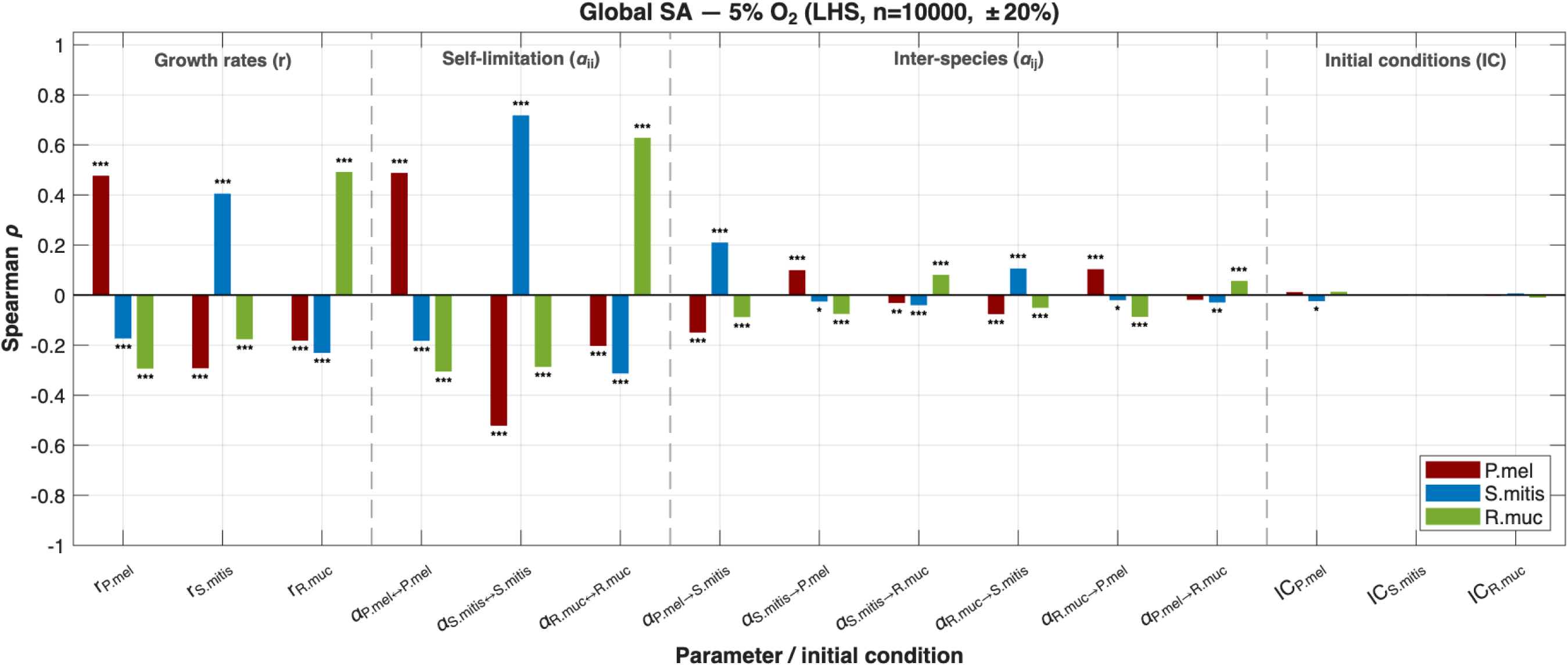
Global sensitivity analysis at 5% O_2_. All 12 model parameters and 3 initial conditions were perturbed simultaneously within ±20% of their fitted values using Latin hypercube sampling (n = 10,000). The bars show Spearman rank correlation (ρ) between each parameter value and the equilibrium relative abundance of each species across the sampled parameter sets. Because self-limitation coefficients are negative, a positive ρ for α_ii_ indicates that weaker self-limitation is associated with greater abundance. The asterisks indicate statistical significance (p < 0.001, *p < 0.05, **p < 0.01). With n = 10,000, statistically significant correlations can have negligible effect sizes.

**Fig. S5.**
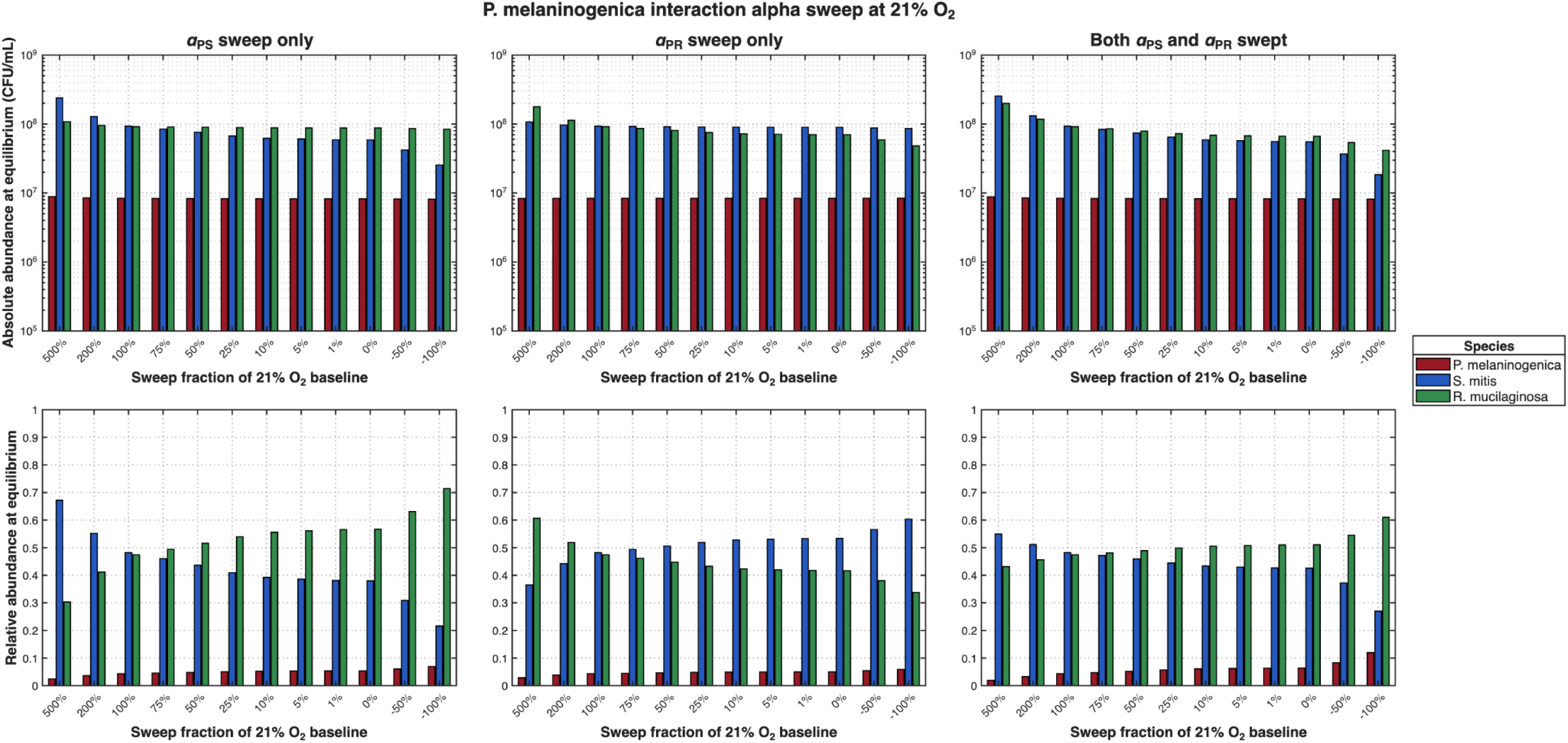
Sweeps of *P. melaninogenica*’s outgoing interactions at 21% O_2_. The interaction coefficients α_PS_ and α_PR_ were independently scaled from -100% to 500% of their fitted values. All other parameters were held at their fitted values. The columns show α_PS_ alone, α_PR_ alone, and both coefficients swept simultaneously at the same fraction of their fitted values. The top row shows absolute abundance (CFU/mL, log scale) and the bottom row shows relative abundance. The 100% position represents the fitted value. The negative scaling values reverse the sign of the corresponding interaction. *P. melaninogenica* absolute abundance varied by less than 8% across all scenarios. The α_PS_ relative abundance panel is shown in Figure 7.

**Fig. S6.**
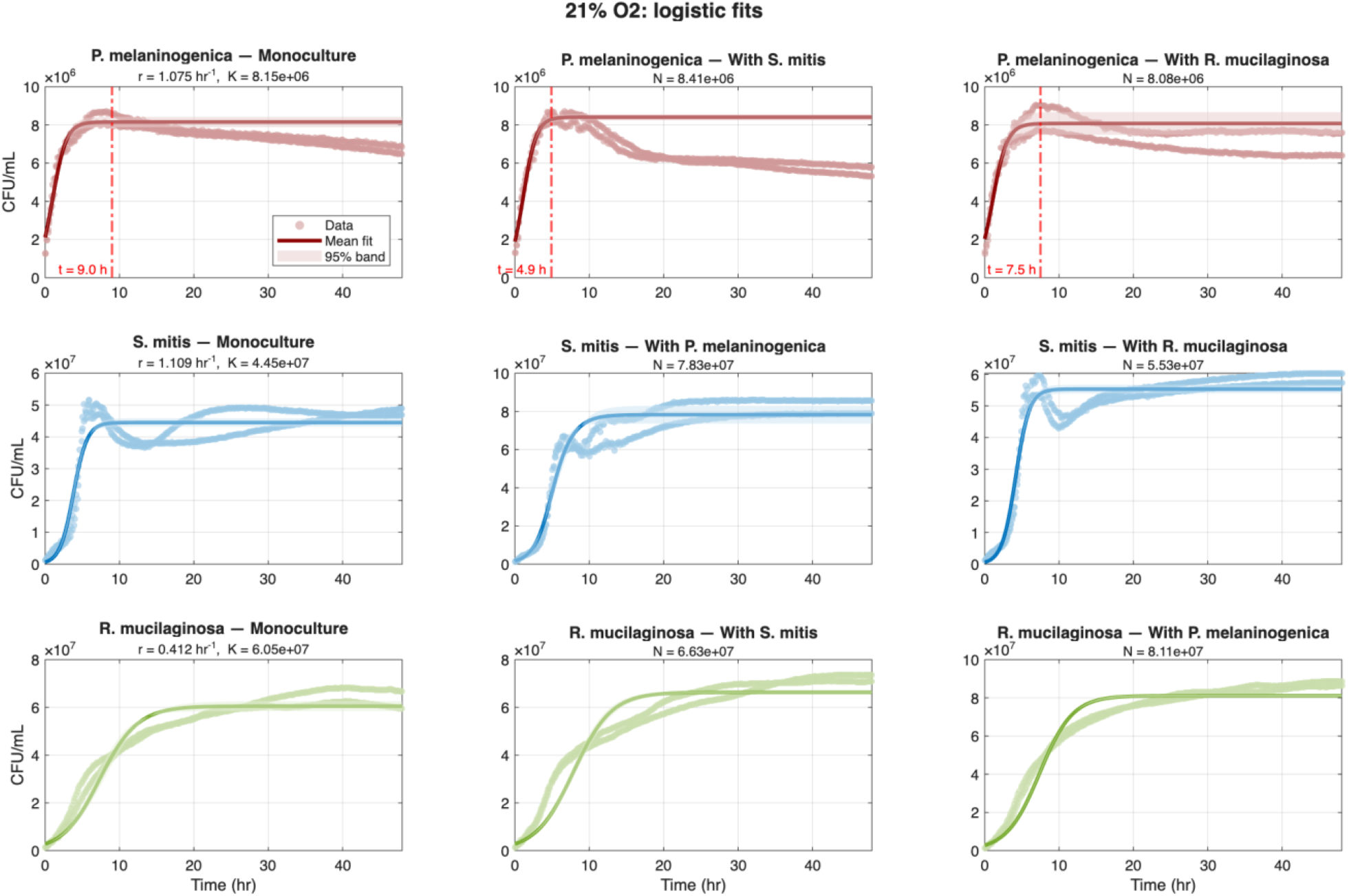
Growth trajectories and logistic fits at 21% O_2_. The rows show each species, and the columns show monoculture and coculture with each partner. The points represent replicate measurements, the lines represent mean logistic fit, and the shading represents the 2.5th to 97.5th percentile range across replicate fits. *P. melaninogenica* trajectories declined after an initial peak and were fitted to the growth phase only. The fitting period was truncated at the first confirmed peak indicated by the red-dash-dot line and labeled with the truncation time (Methods). All other trajectories were fitted across the full 48-hour series. Panel annotations give the fitted growth rate (r) and carrying capacity (K) for monocultures and the coculture carrying capacity (N) otherwise. The *P. melaninogenica* and *R. mucilaginosa* cocultures combine one retained replicate with one supplementary replicate after combination exclusions (n = 2).

**Table S1.**
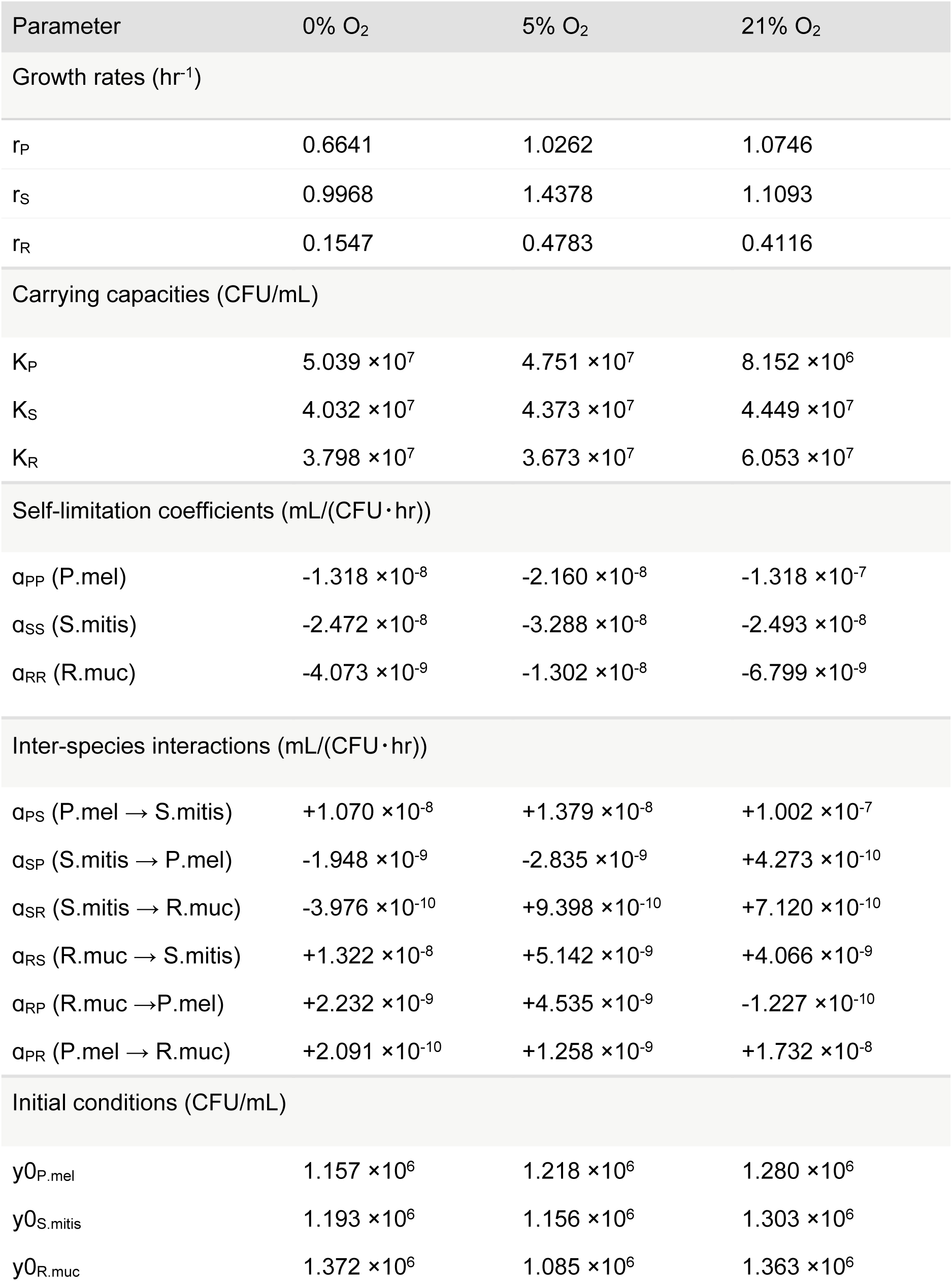
Fitted parameters across oxygen conditions. Growth rates (r), carrying capacities (K), self-limitation and inter-species interaction coefficients (α_ij_, the effect of species i on species j), and initial conditions (y0). Carrying capacities satisfy K = -r/α_ii_. At 0% O_2_, each species was parameterized from two independent pairwise experiments, and parameters r and α_ii_ are averaged across them. *P. melaninogenica* parameters at 21% O_2_ derive from peak-anchored fits (Fig. S6).

| Parameter | 0% O<sub>2</sub> | 5% O<sub>2</sub> | 21% O<sub>2</sub> |
|---|---|---|---|
| Growth rates (hr<sup>-1</sup>) |  |  |  |
| r<sub>P</sub> | 0.6641 | 1.0262 | 1.0746 |
| r<sub>S</sub> | 0.9968 | 1.4378 | 1.1093 |
| r<sub>R</sub> | 0.1547 | 0.4783 | 0.4116 |
| Carrying capacities (CFU/mL) |  |  |  |
| K<sub>P</sub> | 5.039 ×10<sup>7</sup> | 4.751 ×10<sup>7</sup> | 8.152 ×10<sup>6</sup> |
| K<sub>S</sub> | 4.032 ×10<sup>7</sup> | 4.373 ×10<sup>7</sup> | 4.449 ×10<sup>7</sup> |
| K<sub>R</sub> | 3.798 ×10<sup>7</sup> | 3.673 ×10<sup>7</sup> | 6.053 ×10<sup>7</sup> |
| Self-limitation coefficients (mL/(CFU·hr)) |  |  |  |
| α<sub>PP</sub> (P.mel) | -1.318 ×10<sup>-8</sup> | -2.160 ×10<sup>-8</sup> | -1.318 ×10<sup>-7</sup> |
| α<sub>SS</sub> (S.mitis) | -2.472 ×10<sup>-8</sup> | -3.288 ×10<sup>-8</sup> | -2.493 ×10<sup>-8</sup> |
| α<sub>RR</sub> (R.muc) | -4.073 ×10<sup>-9</sup> | -1.302 ×10<sup>-8</sup> | -6.799 ×10<sup>-9</sup> |
| Inter-species interactions (mL/(CFU·hr)) |  |  |  |
| α<sub>PS</sub> (P.mel → S.mitis) | +1.070 ×10<sup>-8</sup> | +1.379 ×10<sup>-8</sup> | +1.002 ×10<sup>-7</sup> |
| α<sub>SP</sub> (S.mitis → P.mel) | -1.948 ×10<sup>-9</sup> | -2.835 ×10<sup>-9</sup> | +4.273 ×10<sup>-10</sup> |
| α<sub>SR</sub> (S.mitis → R.muc) | -3.976 ×10<sup>-10</sup> | +9.398 ×10<sup>-10</sup> | +7.120 ×10<sup>-10</sup> |
| α<sub>RS</sub> (R.muc → S.mitis) | +1.322 ×10<sup>-8</sup> | +5.142 ×10<sup>-9</sup> | +4.066 ×10<sup>-9</sup> |
| α<sub>RP</sub> (R.muc →P.mel) | +2.232 ×10<sup>-9</sup> | +4.535 ×10<sup>-9</sup> | -1.227 ×10<sup>-10</sup> |
| α<sub>PR</sub> (P.mel → R.muc) | +2.091 ×10<sup>-10</sup> | +1.258 ×10<sup>-9</sup> | +1.732 ×10<sup>-8</sup> |
| Initial conditions (CFU/mL) |  |  |  |
| y0<sub>P.mel</sub> | 1.157 ×10<sup>6</sup> | 1.218 ×10<sup>6</sup> | 1.280 ×10<sup>6</sup> |
| y0<sub>S.mitis</sub> | 1.193 ×10<sup>6</sup> | 1.156 ×10<sup>6</sup> | 1.303 ×10<sup>6</sup> |
| y0<sub>R.muc</sub> | 1.372 ×10<sup>6</sup> | 1.085 ×10<sup>6</sup> | 1.363 ×10<sup>6</sup> |

